# Efficient Generation of Trunk Neural Crest Cells from Human Pluripotent Stem Cells for Derivation of Peripheral Neurons and Glia

**DOI:** 10.64898/2026.12.10.772764

**Authors:** Zhixin Liao, India R Cabot, Julian Chow, Lucy A Moss, Nisha R Iyer

## Abstract

Trunk neural crest cells (TNCs) give rise to peripheral nervous system lineages including dorsal root ganglia neurons, sympathetic ganglia neurons, and Schwann cells. However, most human pluripotent stem cell (hPSC) differentiation protocols for TNCs require transgenic cell lines or cell sorting to achieve high purity. Here, we establish a feeder-free method that enables differentiation of TNCs at >95% efficiency through a neuromesodermal progenitor (NMP) intermediate. Cryopreserved TNCs can be modularly differentiated into capsaicin-responsive nociceptors, nicotine-responsive sympathetic neurons, and myelinating Schwann cells. These downstream lineages retain thoracolumbar HOX profiles resembling those of primary cells, unlike those from other protocols. We anticipate that this novel TNC protocol can be applied broadly to patient-derived hPSCs for basic and translational applications, including the study of chronic pain, peripheral neuropathies, autonomic dysfunction, and neuroblastoma.

**Highlights:**

- Transgenic- and sorting-free hPSC differentiation protocol yields >95% SOX10^+^/AP2*α*^+^ trunk neural crest cells (TNCs) expressing *HOXC9*.
- A two-day delay between neuromesodermal progenitor differentiation and neural crest induction prevents spinal cord bias.
- Cryopreserved TNCs differentiate into sensory neurons, sympathetic neurons, and Schwann cells with thoracolumbar *HOX* profiles.

**Graphical Abstract:** 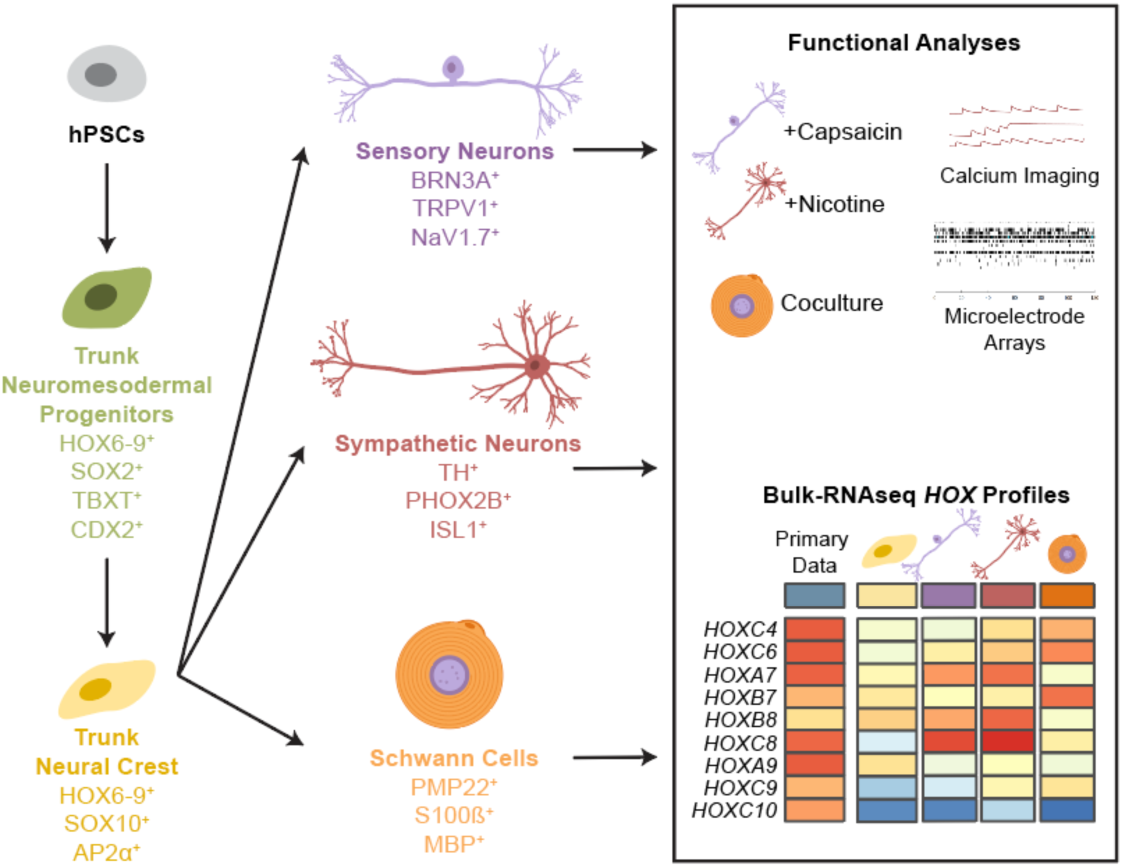

**eTOC Blurb:** In this article, Iyer and colleagues developed a feeder-free, high-efficiency protocol to generate trunk neural crest cells (TNCs) without the need for transgenic cell lines or sorting. These TNCs can be directed into sensory neurons, sympathetic neurons, and Schwann cells retaining trunk *HOX* identity, providing a more mimetic cell source for modeling trunk PNS disease and injury.

## Introduction

The neural crest is a transient, multipotent stem cell population essential for vertebrate development, giving rise to a wide range of cell types and structures throughout the body. Importantly, lineage potential along the anterior–posterior axis is dependent on neural crest regional identity, established through *HOX* gene expression.^1^ *HOX*-null cranial neural crest (CNC) and *HOX5*-expressing vagal neural crest (VNC) contribute broadly to the peripheral nervous system (PNS), craniofacial cartilage and bone, and portions of the cardiovascular system; *HOX9*-expressing trunk neural crest cells (TNCs) give rise to dorsal root ganglia (DRG) sensory neurons (SenNs), sympathetic ganglia (SG) sympathetic neurons (SympNs), Schwann cells (SCs), melanocytes, and adrenal chromaffin cells^1–5^; and *HOX11*-expressing sacral neural crest (SNC) contributes to the enteric nervous system^2–5^. In particular, disruptions to the development, differentiation, or maturation of TNCs can contribute to disorders such as peripheral neuropathies^6,7^, autonomic dysfunction^8–10^, chronic pain^11,12^, and neuroblastoma^13,14^. However, the study of human TNCs is limited by their inaccessibility, as they appear within the first trimester and are diffusely distributed in the developing embryo^15^, necessitating the development of alternative sources such as human pluripotent stem cells (hPSCs).

There are numerous methods to efficiently derive neural crest cells from hPSCs, but the vast majority of published protocols and commercially available kits generate cranial neural crest cells that lack expression of posterior *HOX* genes.^16–25^ The addition of WNT and retinoic acid (RA) can promote expression of vagal *HOX5* genes^26–28^, but not more caudal regions. Recent *in vivo* findings across multiple vertebrate models, including mouse^29,30^ and zebrafish^31,32^, have demonstrated that trunk and sacral neural crest identities require differentiation through a key developmental intermediate: neuromesodermal progenitors (NMPs). NMPs are tripotent axial stem cells that drive embryonic elongation and give rise to spinal cord, paraxial mesoderm, and posterior neural crest lineages.^33^ Their specification is regulated by WNT and FGF signaling, which maintain the SOX2^+^/TBXT^+^ NMP state while driving progressive, colinear activation of posterior *HOX* genes during axial elongation.^34,35^ Newer hPSC differentiation strategies that first generate trunk-like NMP intermediates and subsequently induce neural crest through WNT and BMP-mediated dorsalization have successfully produced SOX10^+^ TNCs expressing *HOX6–9*^36–41^.

Despite recent advances, current hPSC differentiation strategies remain limited in their ability to generate TNCs and their derivatives efficiently and reproducibly, in part because suboptimal NMP induction is further diluted during downstream differentiation. Published TNC differentiation efficiencies range from 20% to 50%^38,41^; achieving yields greater than 90% requires transgenic cell lines and labor-intensive fluorescence-activated cell sorting to purify the intermediate NMP population or final TNC population^37,38^. These additional steps compromise cell viability, scalability, and applicability to diverse patient-derived hiPSC lines, thereby limiting accessibility for many laboratories interested in studying TNCs.

To address current limitations, we established a feeder-free, scalable protocol for adherent culture of TNCs that achieves >95% SOX10^+^ differentiation efficiency. We reasoned that starting from an optimized trunk NMP culture would improve downstream TNC specification and found that delaying exposure to neural crest induction factors was critical for enhancing TNC differentiation by preventing premature bias toward a spinal cord fate. Using adapted methods from the literature, we demonstrate multilineage potency by generating DRG SenNs, SympNs, and SCs that retain caudal *HOX* profiles similar to primary cells. Overall, this approach significantly improves upon existing protocols and establishes a foundation for developing physiologically relevant *in vitro* models and cell therapies from TNCs and their derivatives.

## Results

### Optimized Differentiation of TNCs from NMPs

We sought to develop a TNC protocol appendable to a highly efficient NMP differentiation method^42,43^ that we have previously shown generates >90% SOX2^+^/TBXT^+^ NMPs using fibroblast growth factor 8 (FGF8) and Wnt agonist CHIR99021 within 7 days *in vitro* (DIV7) (Figure 1A-C, Supplementary Figure S2A). Less than 3% of cells were SOX2^-^/TBXT^-^, and remaining SOX2^+^/TBXT^-^ cells were indicative of a neural bias (Figure 1C). NMP cultures also uniformly expressed CDX2 (Figure 1B, Supplementary Figure S2A), which regulates *HOX* gene expression during anterior–posterior body patterning. While other methods^37–39^ typically add neural crest induction morphogens (TGFβ and ALK4/5/7 inhibitor SB431542, CHIR99021, bone morphogenic protein 4 BMP4) immediately following NMP differentiation, we found that this produced heterogeneous cultures: SOX10^+^ TNCs emerged in high-density regions while PAX6^+^ spinal progenitors appeared in low-density regions (Supplementary Figure S1A). We discovered that a two-day interval after NMP re-seeding, during which cells were maintained in E6 media without additional factors, was essential for optimal SOX10^+^ TNC yields (Figure 1A, Supplementary Figure S1C). This interval also yielded an evenly distributed monolayer at DIV15 (Supplementary Figure S3A). Making this gap shorter or longer compromised SOX10 expression (Supplementary Figure S1B, D). By DIV15, optimized cultures reproducibly showed robust upregulation of canonical neural crest markers *SOX10* and *TFAP2A* (Figure 1D), with 96.69% ± 1.24% of cells co-expressing SOX10 and AP2*α* (Figure 1E-F, Supplementary Figure S3B-C). Differentiation efficiencies were comparable across multiple hPSC lines (Supplementary Figure S2), demonstrating protocol robustness.

**Figure 1.**
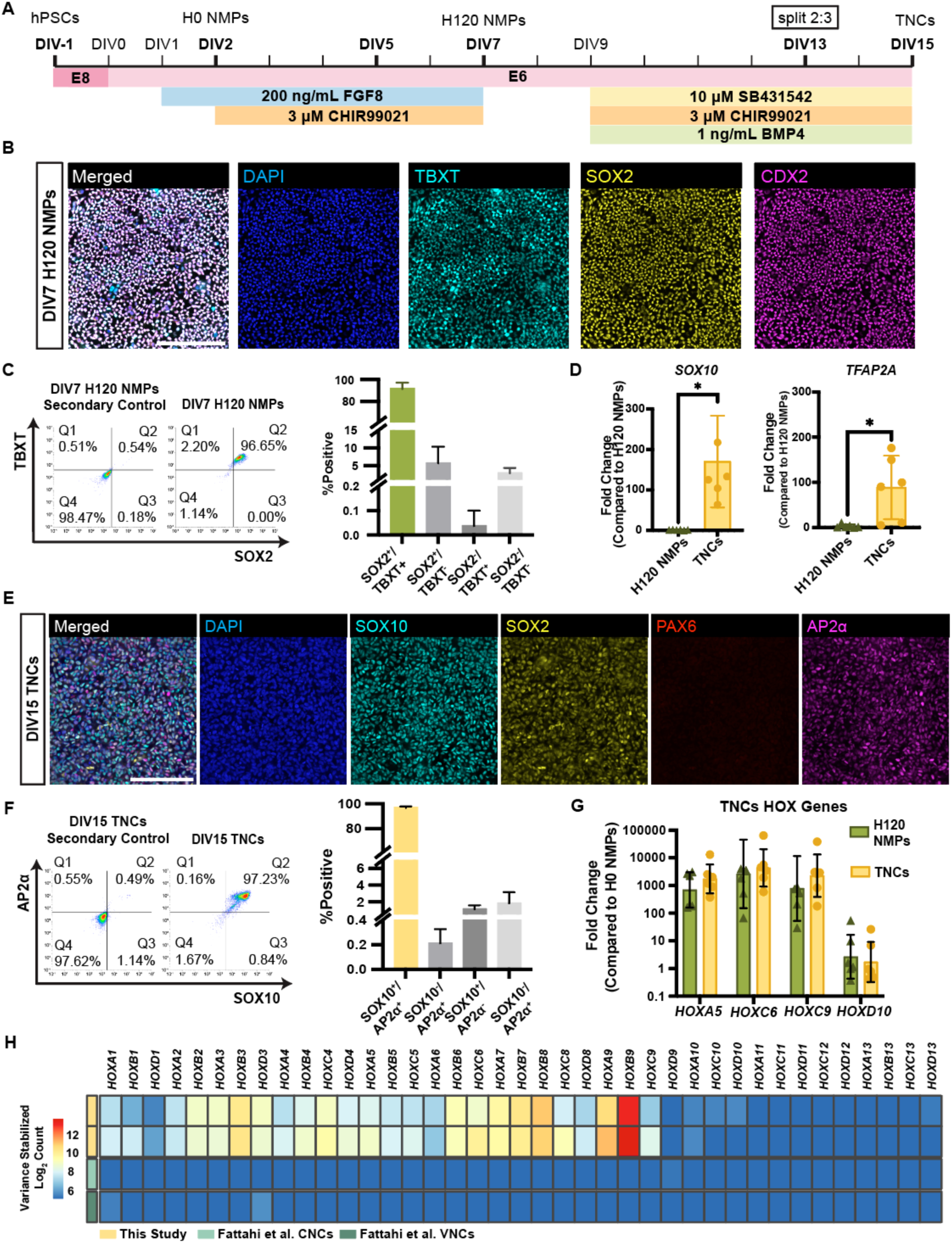
High efficiency differentiation of trunk neural crest cells (TNCs) from neuromesodermal progenitors (NMPs). (A) Differentiation schematic of TNCs from hPSCs through an H120 NMP intermediate. (B) Immunocytochemistry staining of H120 NMPs at DIV7 differentiated from WA09 hESCs. Co-expression of BRACHYURY (T, cyan), SOX2 (yellow), and CDX2 (magenta) demonstrates bipotency for ectodermal and mesodermal fate and positivity for upstream *HOX* gene regulator. Scale bar = 200µm. (C) Flow cytometry of SOX2 and TBXT expression at DIV7. The negative control was stained with secondary antibodies only. SOX2^+^/TBXT^+^ 91.39% ± 4.82%; SOX2^+^/TBXT^-^ 5.66% ± 3.85%; SOX2^-^/TBXT^+^ 0.04% ± 0.05%; SOX2^-^/TBXT^-^ 2.85% ± 1.22%; n = 3 biological replicates. (D) qRT-PCR for neural crest markers *SOX10* and *TFAP2A* confirms higher RNA-level expression in TNCs than NMPs. NMPs, n = 5 biological replicates with 3 different hPSC cell lines; TNCs, n = 6 biological replicates with 3 different hPSC cell lines. Error bars represent mean ± SD. *SOX10*, Welch’s t test, * p = 0.0147; *TFAP2A*, Kolmogorov-Smirnov test, * p = 0.026. (E) Immunocytochemistry staining for neural crest markers SOX10 (cyan) and AP2*α* (magenta), as well as neuroectoderm marker SOX2 (yellow) at DIV15. Differentiated from WA09 hESCs. Scale bar = 200µm. (F) Flow cytometry quantification of SOX10 and AP2*α* expression at DIV15. SOX10^+^/AP2*α*^+^ 96.69% ± 1.14%; SOX10^-^/AP2*α*^+^ 0.29% ± 0.23%; SOX10^+^/AP2*α*^-^ 1.23% ± 0.51%; SOX10^-^/AP2*α*^-^ 1.72% ± 1.25%; n = 6 biological replicates with 3 different hPSC cell lines. (G) qRT-PCR for HOX genes shows no region shift from NMPs after TNC differentiation and confirms trunk identity. Error bars represent mean ± SD. NMPs, n = 5 biological replicates with 3 different hPSC cell lines; TNCs, n = 6 biological replicates with 3 different hPSC cell lines. One-way ANOVA followed by Tukey’s post hoc test. No statistical significance discovered. (H) Bulk RNA-seq heatmap showing complete *HOX* profiles of DIV15 TNCs and other hPSC-derived CNCs and VNCs.

We next evaluated whether TNCs retained the axial identity of the NMPs from which they were derived. qRT-PCR showed no significant difference in *HOXA5*, *HOXC6*, and *HOXC9* between TNCs and trunk NMPs, consistent with retention of thoracic identity (Figure 1G). Bulk RNA sequencing (bulk-RNAseq) was performed to fully characterize *HOX* profiles and compare our TNCs against published hPSC-derived CNC and VNC datasets.^26^ Our protocol reproducibly generated TNCs that expressed trunk-associated paralog groups *HOX1-9*^44^, while lumbar-associated paralog groups *HOX10-13* showed minimal expression (Figure 1H). In comparison, both CNC and VNC datasets showed negligible *HOX* expression. Together, these results show that enriched NMPs combined with a defined temporal delay in morphogen exposure enables high efficiency differentiation of TNCs for cryopreservation and/or further differentiation to downstream lineages, including SenNs, SympNs, and SCs.

### Differentiation of DRG SenNs from TNCs

DRG SenNs derived from TNCs^45^ are distinct from CNC-derived trigeminal ganglia sensory neurons, which are the focus of most hPSC-derived nociceptor protocols^17,25,46–49^. Rodent and human transcriptional and translational studies have shown that DRG SenNs express *HOX* genes^50–53^ as well as differential responses to injury^54^ and pain treatments^51,55^, suggesting intrinsic differences in cell identity that may be significant for *in vitro* modeling. To our knowledge, no method has yet generated DRG SenNs with verified trunk identity. Adapting published differentiation protocols^46,49^, cryopreserved TNCs were thawed and seeded at low density in media containing nerve growth factor (NGF), which supports the development and survival of SenNs^56,57^ (Figure 2A). At DIV22, 100% of peripherin-expressing (PRPH^+^) neurons co-expressed ISL1 and BRN3A (Figure 2B-C), though non-neuronal proliferating cells were also observed. Cultures were treated with mitotic inhibitors for extended maturation, as is common in other protocols.^46^ By DIV29, SenNs expressed characteristic markers including peptidergic nociceptor marker calcitonin gene related peptide (CGRP), thermoreceptor TRPV1, and pain-associated sodium ion channels SCN10A (Na_V_1.8) and SCN9A (Na_V_1.7) (Figure 2D). qRT-PCR showed significant downregulation of neural crest marker *SOX10* at DIV36 compared to TNCs at DIV15 (Figure 2E). Alongside canonical sensory neuron markers *POU4F1* (BRN3A), nociception-related markers *TRPV1*, *SCN10A*, *TRPA1*, and *SCN11A* (Na_V_1.9) were also detected (Figure 2F-J). Finally, we observed increased expression of *HOXA5* and *HOXC6* with SenN maturation compared to TNCs, but no change in more caudal *HOX* expression (Figure 2K), suggesting that trunk regional identity does not shift with SenN differentiation and maturation.

**Figure 2.**
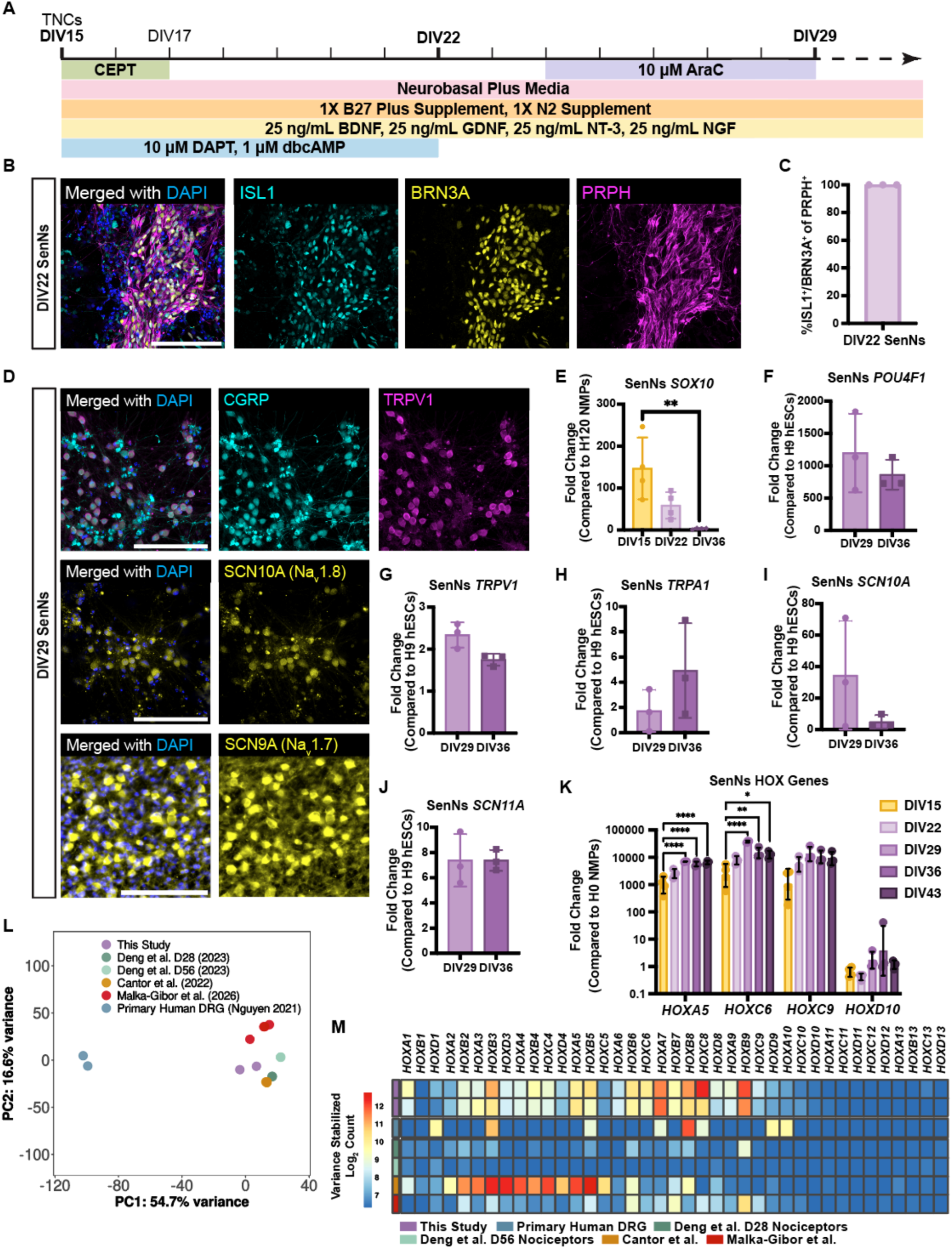
Sensory neuron (SenN) differentiation from TNCs. (A) Differentiation schematic of SenNs from TNCs. (B) Representative immunocytochemistry staining of DIV22 SenNs showing ISL1 (cyan), BRN3A (yellow), and PRPH (magenta). Scale bar = 150µm. (C) Quantification of percentage of ISL1^+^/BRN3A^+^ cells in total PRPH^+^ neurons. Error bars represent mean ± SD. n = 3 biological replicates, each counted for 5 FOVs and >600 cells. (D) Representative immunocytochemistry staining of DIV29 nociceptors. Upper panel: CGRP (cyan), TRPV1 (magenta). Middle panel: SCN10A (yellow). Bottom: SCN9A (yellow). Scale bar = 150µm. (E) qRT-PCR for neural crest marker *SOX10* of DIV22 - DIV36 SenNs. Error bars represent mean ± SD. n = 4 biological replicates. One-way ANOVA (p = 0.0055) followed by Tukey’s post hoc test, ** p = 0.0045. (F) qRT-PCR for sensory neuron marker *POU4F1* at DIV29 and DIV36. Error bars represent mean ± SD. n = 3 biological replicates. Kolmogorov-Smirnov test, p = 0.6000. (G) qRT-PCR for nociceptor marker *TRPV1* at DIV29 and DIV36. Error bars represent mean ± SD. n = 3 biological replicates. Welch’s t test, p = 0.0585. (H) qRT-PCR for nociceptor marker *TRPA1* at DIV29 and DIV36. Error bars represent mean ± SD. n = 3 biological replicates. Welch’s t test, p = 0.2778. (I) qRT-PCR for nociceptive ion channel *SCN10A* at DIV29 and DIV36. Error bars represent mean ± SD. n = 3 biological replicates. Welch’s t test, p = 0.2772. (J) qRT-PCR for nociceptive ion channel *SCN11A* at DIV29 and DIV36. Error bars represent mean ± SD. n = 3 biological replicates. Welch’s t test, p = 0.9980. (K) qRT-PCR for *HOX* genes shows >100-fold *HOXA5*, *HOXC6*, and *HOXC9* expression in SenNs at all timepoints. Error bars represent mean ± SD. n = 4 biological replicates. One-way ANOVA with Dunnett’s post hoc test. *HOXA5*: ANOVA **** p < 0.0001, post hoc **** p < 0.0001. *HOXC6*: ANOVA **** p < 0.0001, post hoc **** p < 0.0001, ** p = 0.0074, * p = 0.0280. (L) PCA plot of RNA-seq experiment showing distinct molecular signatures among DIV36 SenNs from this study, primary DRG, and other hPSC-derived SenNs. (M) Heatmap showing complete *HOX* profiles of DIV36 SenNs from this study, primary DRG, and other hPSC-derived SenNs.

We performed bulk-RNAseq to compare our SenNs against published hPSC-derived SenNs^46,58,59^ and primary human DRG^60^. Principal component analysis (PCA) separated all hPSC-derived populations from primary DRG along PC1 (54.7% of variance; Figure 2L). By Spearman rank correlation, our SenNs correlated with primary DRG as strongly as other hPSC-derived SenNs (ρ = 0.36-0.39 vs. 0.36-0.38), with strong similarity between hPSC methods (ρ = 0.81-0.97; Supplementary Figure S5A). Coupled with broad expression of key neural crest- and nociceptor-specific genes, (e.g., *BDNF*, *NTRK2*, *P2RX3*, *PRPH*, *RET*, *RUNX1*, *SCN9A*, *SLC17A6*, *TAC1*, and *TRPA1*) (Supplementary Figure S5D), these data indicate that our cells are comparable to those from established protocols used for *in vitro* modeling. A key distinction is HOX gene expression. Similar to TNCs, our SenNs demonstrate colinear expression of *HOX1–9* paralogs. Primary DRG expressed *HOX1–10* paralogs discretely rather than continuously (Figure 2M), consistent with the greater maturity and mixed cellular composition of the harvested tissue. In contrast, SenNs from Deng et al. and Malka-Gibor et al. showed minimal *HOX* expression, and those from Cantor et al. expressed *HOX2–5* (with scattered *HOX6* and *HOX8*), a profile consistent with hindbrain or upper cervical rather than thoracic identity. Thus, our protocol yields SenNs that better recapitulate the truncal regional identity of human DRG than existing methods; although this does not alter classical nociceptor marker expression, it may shape other uncharacterized properties, including circuit connectivity.

A defining functional property of TRPV1^+^ SenNs is responsiveness to noxious stimuli, such as capsaicin^61,62^. To evaluate functional activity in TNC-derived SenNs, we thawed and seeded TNCs onto microelectrode arrays (MEAs) for network-level electrophysiology or used Fluo-4 calcium dye to monitor real-time changes of intracellular Ca^2+^ handling (Figure 3A,D). MEA recordings revealed spontaneous activity as early as DIV26, with a sporadic firing pattern consistent with previous reports on hPSC-derived sensory neurons^46,49,63^ (Figure 3B). When treated with capsaicin, cultures did not show a significant increase in relative weighted mean firing rate (Figure 3C), likely because network-level extracellular field potentials are not able to detect diffuse, asynchronous activation of individual TRPV1^+^ SenNs^64^. However, calcium imaging was able to isolate capsaicin-induced stimulation responses in individual neurons; compared to vehicle-treated controls, capsaicin stimulation caused a significant increase in calcium transients with respect to spontaneous baseline activity (Figure 3D-F). Together, these results demonstrate that TNCs can be efficiently directed into functional SenNs with characteristic molecular, morphological, and electrophysiological features while retaining caudal positional identity similar to human DRG *in vivo*.

**Figure 3.**
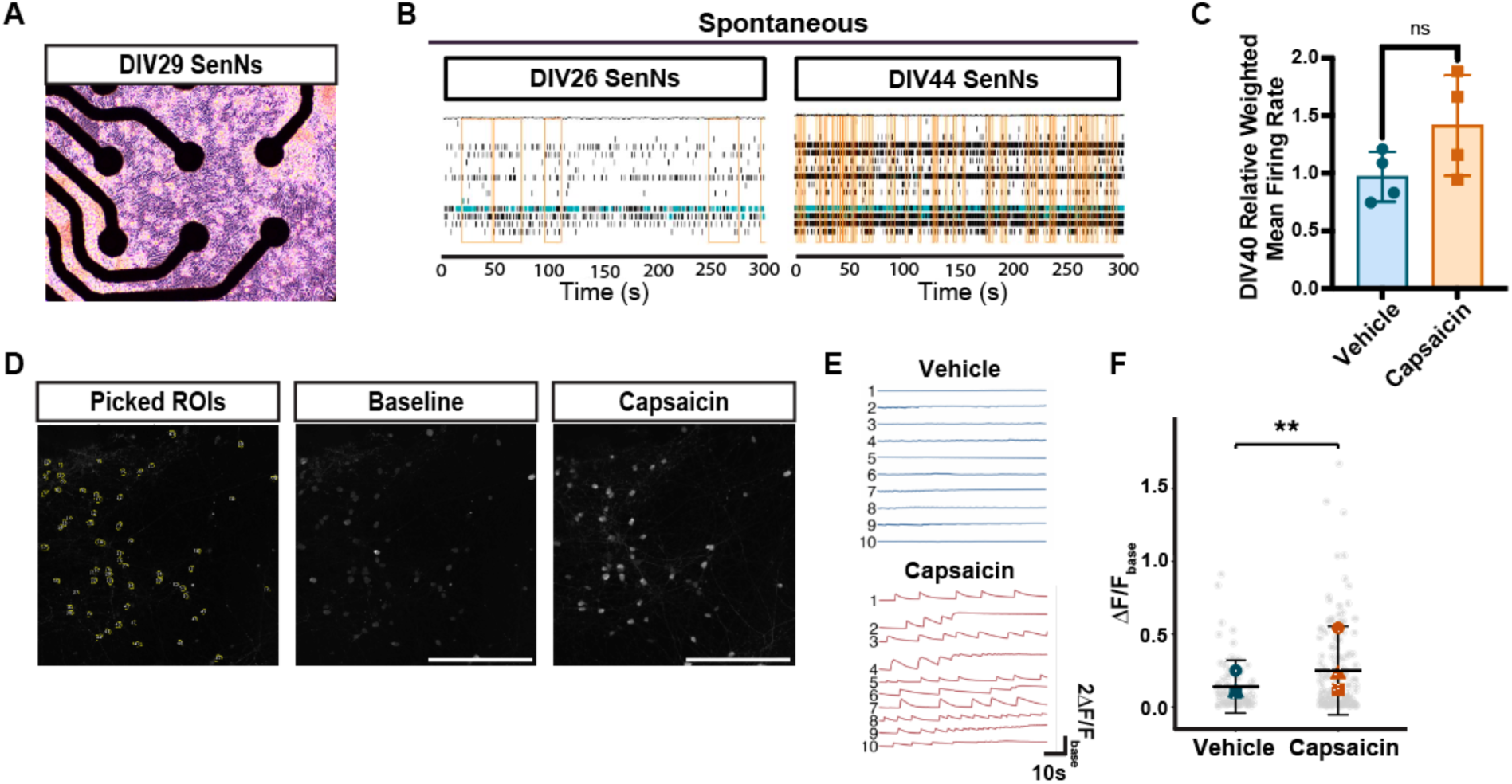
Functional characterization of SenNs with MEA and calcium imaging. (A) Representative brightfield image of SenNs seeded on MEA plates at DIV29 showing electrode coverage. (B) Raster plots of SenN spontaneous activity on DIV26 and DIV44. (C) Relative weighted mean firing rate of DIV44 SenNs treated with DMSO (vehicle) and 500nM of capsaicin. Error bars represent mean ± SD. n = 3 biological replicates. Welch’s t test. (D) Representative demonstration of manually picked ROIs for calcium imaging analyses. (E) ΔF/F_base_ traces showing vehicle and capsaicin-evoked calcium responses. (F) Mean ΔF/F_base_ after 30 minutes of vehicle or capsaicin treatment. Vehicle treatment, n = 90 DIV31-33 nociceptors from 3 biological replicates; capsaicin treatment, n = 176 DIV 31-33 nociceptors from 3 biological replicates. ** p = 0.00121, Welch’s t test.

### SympN Differentiation from TNCs

SympNs develop from TNCs through a migrating sympathoblast intermediate that contributes to SG, adrenal medulla, and Schwann cell development.^65^ *HOX* expression in the human SG remains largely uncharacterized, as available datasets have not been used to analyze axial identity.^66^ To differentiate SympNs, we adapted published 3D differentiation methods^37,67,68^ to simplify the workflow for adherent 2D culture, an approach supported by prior reports^41,69^. TNCs were thawed and directed to sympathoadrenal precursors by exposure to BMP and Shh agonists for four days^38^, then cultured in neuronal maturation media containing BDNF, GDNF, NGF, and ascorbic acid (Figure 4A). By DIV22, 73.31% ± 4.20% of cells expressed the autonomic marker PHOX2B with persistent co-expression of ISL1, tyrosine hydroxylase (TH) and low-level choline acetyltransferase (ChAT) (Figure 4B-D), confirming SympN rather than parasympathetic fate^70^. qRT-PCR showed significant downregulation of *SOX10* with SympN maturation (Figure 4E), while *PHOX2B* expression remained at least >100,000-fold higher than hPSCs (Figure 4F). By DIV43, dopamine β-hydroxylase (*DβH*) responsible for norepinephrine production was upregulated by 1000-fold in SympNs compared to hPSCs (Figure 4G), confirming noradrenergic fate. Unlike SenNs, SympNs at DIV43 show significantly increased expression of *HOXD10* compared to DIV15 TNC controls, suggesting that the autonomic differentiation and maturation processes caudalized cultures to a thoracolumbar identity (Figure 4H), possibly due to high BMP4^71^ signaling.

**Figure 4.**
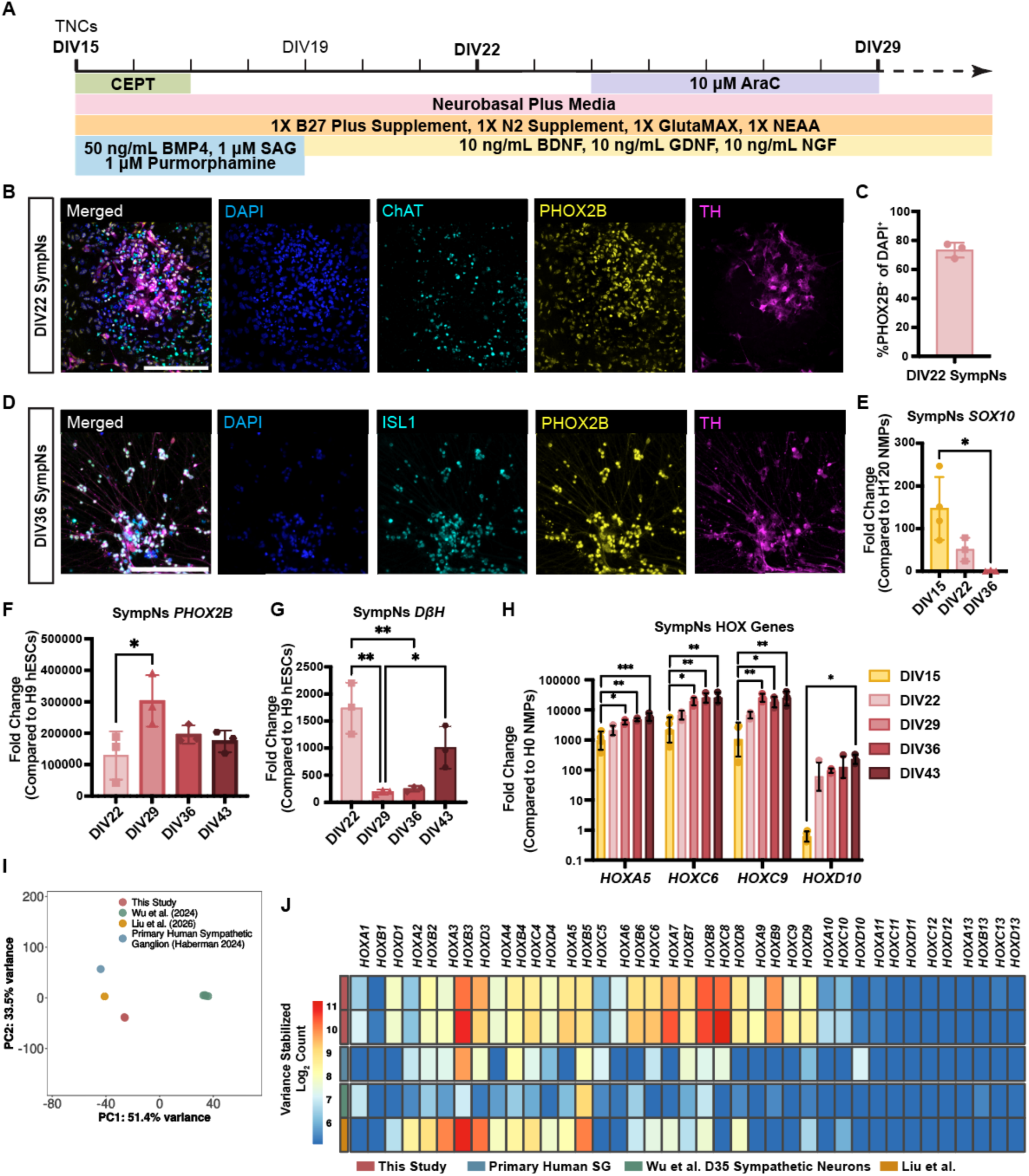
Sympathetic neuron (SympN) differentiation from TNCs. (A) Differentiation schematic of SympNs from TNCs. (B) Representative immunocytochemistry staining of DIV22 SympNs showing ChAT (cyan), PHOX2B (yellow), and TH (magenta). Scale bar = 200µm. (C) Quantification of percentage of PHOX2B^+^ cells in total DAPI^+^ cells. Error bars represent mean ± SD. PHOX2B^+^ 73.31% ± 4.20%; n = 3 biological replicates, each counted for 5 FOVs and >1100 cells. (D) Representative immunocytochemistry staining of DIV36 SympNs showing ISL1 (cyan), PHOX2B (yellow), and TH (magenta). Scale bar = 200µm. (E) qRT-PCR for neural crest marker SOX10 in DIV22 and DIV36 of SympNs. Error bars represent mean ± SD. n = 4 biological replicates. One-way ANOVA (p = 0.0175) followed by Tukey’s post hoc test, * p = 0.0165. (F) qRT-PCR for *PHOX2B* on DIV22, DIV29, DIV36, and DIV43 SympNs. Error bars represent mean ± SD. n = 3 biological replicates. One-way ANOVA (p = 0.0404) followed by Tukey’s post hoc test, * p = 0.0321. (G) qRT-PCR for *DβH* on DIV22, DIV29, DIV36, and DIV43 SympNs. Error bars represent mean ± SD. n = 3 biological replicates. One-way ANOVA (p = 0.0008) followed by Tukey’s post hoc test * p = 0.046, ** p = 0.0012 for DIV22 vs. DIV29 and p = 0.0016 for DIV22 vs. DIV36. (H) qRT-PCR for *HOX* genes testing *HOXA5*, *HOXC6*, *HOXC9*, and *HOXD10* expression in SympNs at all timepoints. Error bars represent mean ± SD. n = 4 biological replicates. One-way ANOVA followed by Dunnett’s post hoc test. *HOXA5*: ANOVA *** p = 0.0003, post hoc * DIV29 p = 0.0118, DIV36 ** p = 0.0020, DIV43 *** p = 0.0002. *HOXC6*: ANOVA ** p = 0.0021, post hoc DIV29 * p = 0.03, DIV36 ** p = 0.0035, DIV43 ** p = 0.003. *HOXC9*: ANOVA ** p = 0.0031, post hoc DIV29 ** p = 0.0045, DIV36 * p = 0.0354, DIV43 ** p = 0.0037. *HOXD10*: ANOVA * p = 0.0313, post hoc ** p = 0.01. (I) PCA plot of RNA-seq experiment showing distinct molecular signatures among DIV36 SympNs from this study, primary SG, and other hPSC-derived SympNs. (J) Heatmap showing complete *HOX* profiles of DIV36 SympNs from this study, primary SG, and other hPSC-derived SympNs.

We conducted bulk-RNAseq to further characterize and compare our SympNs against other 2D hPSC-derived SympNs^68^, sympathetic organoids^72^, and primary human SG^66^. PCA analysis separated hPSC-derived SympNs by Wu et al. from all other populations along PC1 (51.4% of variance), with our DIV36 SympNs and sympathetic organoids by Liu et al. clustered closer to primary human SG (Figure 4I). Spearman rank correlation analyses indicated that our SympNs correlate with primary SG as strongly as those by Wu et al.(both ρ = 0.69), while organoids showed greatest similarity (ρ = 0.73, Supplementary Figure S5B). Together with the expression of sympathetic genes including *CHRNA3*, *GATA3*, *PHOX2B*, and *TH* (Supplementary Figure S5E), these data indicated that our cells are comparable to those from established 2D protocols. As with the SenNs, the key distinction is *HOX* expression. SympNs showed continuous co-linear expression of *HOX1-10* paralogs (Figure 4J), while primary SG expressed *HOX1-10* paralogs discretely, favoring *HOXB* paralogs. In contrast, 2D hPSC-derived SympNs expressed only *HOXA5*, and organoids expressed rostral *HOX1*-*5* paralogs. Together these data indicate that our SympNs and primary SG share a truncal regional identity that is absent from existing hPSC-derived sympathetic models.

Postganglionic SympNs receive cholinergic preganglionic input that is transmitted through nicotinic acetylcholine receptors^73^; application of nicotine *in vitro* mimics this input^68,69^. To evaluate whether our SympNs have this functional characteristic, we thawed TNCs and differentiated them into SympNs on MEAs (Figure 5A). SympNs were spontaneously active on MEAs by DIV26 and shifted from sporadic firing to rhythmic, synchronized activity with maturation, although this rhythmicity abated with extended culture (Figure 5B, C). Treatment with nicotine did not meaningfully alter synchronicity (Figure 5D) but did cause a ∼3-fold increase in mean firing rate in SympN cultures compared to vehicle treatment (Figure 5E). Together, these results demonstrate that TNCs can be efficiently directed into functional noradrenergic SympNs with appropriate molecular and electrophysiological properties.

**Figure 5.**
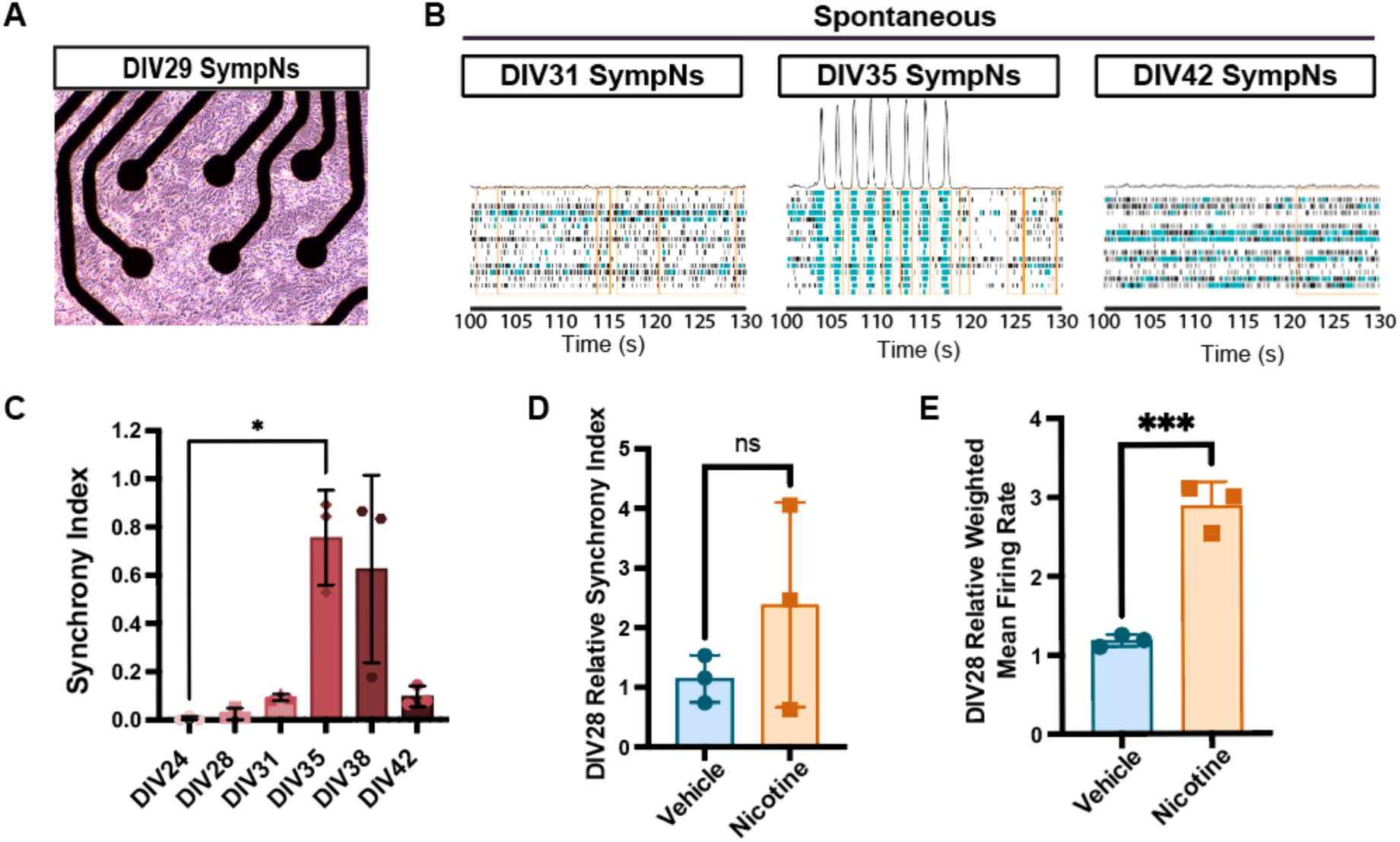
Functional characterization of SympNs with MEA. (A) Representative brightfield image of SympNs seeded on MEA plates at DIV29 showing electrode coverage. (B) Raster plots of SympN spontaneous activity on DIV31, DIV35, and DIV42. (C) Timecourse of synchrony index from DIV24 to DIV42. Kruskal-Wallis test (p = 0.0087), * p = 0.0333. (D) Synchronization index of DIV28 SympNs treated with water (vehicle) and 4 µM nicotine. Error bars represent mean ± SD. n = 3 biological replicates. Welch’s t test, p = 0.3366. (E) Relative weighted mean firing rate of DIV28 SympNs treated with water (vehicle) and 4 µM nicotine. Error bars represent mean ± SD. n = 3 biological replicates. Welch’s t test, *** p = 0.0007.

### SC Differentiation from TNCs

SCs are peripheral glial cells that develop from TNCs primarily through a Schwann cell precursor (SCP) intermediate that arises as neural crest cells associate with outgrowing peripheral axons; biochemical signaling from neurons directs maturation to myelinating or non-myelinating phenotypes^74^. To evaluate the gliogenic potential of our hPSC-derived TNCs we adapted and optimized a published SC differentiation method^75^ to improve reproducibility and integrate cryopreservation steps at DIV33 and DIV45 (Figure 6A). TNCs were expanded as spheroids in FGF2 and CHIR99021, directed to SCPs by exposure to dbcAMP and SB431542 in 2D, and differentiated into SCs using a commercially available serum-free, maturation media (Figure 6A, Supplementary Figure S4A). Immunocytochemistry and qRT-PCR confirmed high expression of SCP markers SOX10, PMP22, S100β, and mature SC marker myelin basic protein (MBP), with more than 90% of DAPI^+^ cells expressing each marker at DIV33, DIV45, and DIV64 (Figure 6D-G, Supplementary Figure S4E-G). MBP expression first appeared nuclear at DIV33 and DIV45 (Figure 6B, Supplementary Figure S4B), consistent with evidence that MBP is translocated into the nucleus in immature myelinating cells prior to myelin formation^76^. By DIV64, MBP had translocated from the nucleus to the cytoplasm, consistent with mature SC phenotypes^77^ (Figure 6C). Notably, cytoplasmic expression of MBP was detected only when immature SCs had been cultured on plastic-bottom plates for more than 10 days, while MBP remained perinuclear in SCs cultured on glass-bottom plates (Supplementary Figure S4D). Finally, we observed that SCs had the same *HOX* profile as the TNCs (Figure 6H), demonstrating that SC differentiation and maturation does not shift truncal identity, though a caudalizing trend could be due to prolonged exposure to FGF and WNT signaling^40,78–80^.

**Figure 6.**
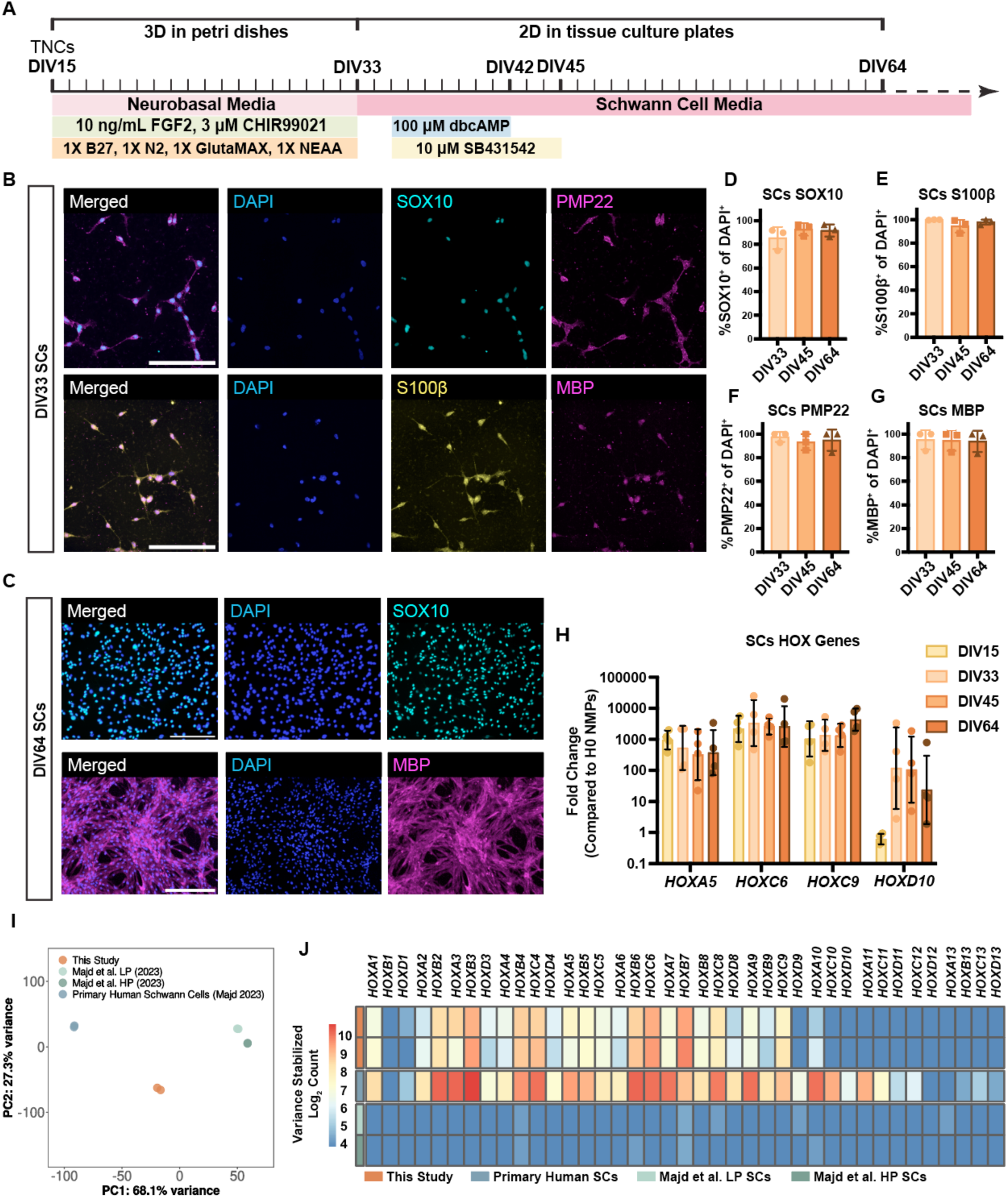
Schwann cell (SC) differentiation from TNCs. (A) Differentiation schematic of SCs from TNCs. (B) Representative immunocytochemistry staining of DIV33 SC progenitors showing SOX10 (cyan, upper panel), PMP22 (magenta, upper panel), S100β (yellow, lower panel), and MBP (magenta, lower panel). Scale bar = 200µm. (C) Representative immunocytochemistry staining of DIV64 SCs on plastic-bottom plates showing SOX10 (cyan, upper panel) and cytoplasmic MBP (magenta, lower panel). Scale bar = 200µm. (D) Quantification of percentage of SOX10^+^ cells in DAPI^+^ cells at DIV33, DIV45, and DIV64. n = 3 biological replicates and >200 total DAPI^+^ cells per replicate. One-way ANOVA, p = 0.4221. (E) Quantification of percentage of S100β ^+^ cells in DAPI^+^ cells at DIV33, DIV45, and DIV64. n = 3 biological replicates and >170 total DAPI^+^ cells per replicate. Kruskal-Wallis test, p = 0.0964. (F) Quantification of percentage of PMP22^+^ cells in DAPI^+^ cells at DIV33, DIV45, and DIV64. n = 3 biological replicates and >200 total DAPI^+^ cells per replicate. Kruskal-Wallis test, p = 0.8929. (G) Quantification of percentage of MBP^+^ cells in DAPI^+^ cells at DIV33, DIV45, and DIV64. n = 3 biological replicates and >170 total DAPI^+^ cells per replicate. Kruskal-Wallis test, p = 0.4571. (H) qRT-PCR for *HOX* genes testing *HOXA5*, *HOXC6*, *HOXC9*, and *HOXD10* expression in SCs at all timepoints. Error bars represent mean ± SD. n = 4 biological replicates. One-way ANOVA followed by Dunnett’s post hoc test, p= 0.5844. (I) PCA plot of RNA-seq experiment showing distinct molecular signatures among DIV64 SCs from this study, primary SCs, and high and low passage SCs from Majd et al. (2023). (J) Heatmap showing complete *HOX* profiles of DIV64 SCs from this study, primary SCs, and high and low passage SCs from Majd et al. (2023).

We performed bulk-RNAseq to compare our SCs against hPSC-derived SCs by Majd et al. and primary human SCs.^75^ PCA analysis separated primary SCs from the two Majd et al. hPSC-derived SC populations along PC1 (68.1% variance), with our DIV64 SCs positioned between them (Figure 6I). Spearman rank correlation revealed the same similarity pattern to primary SCs, with our SCs correlated with primary SCs at ρ =0.82-0.84, and the SCs at ρ = 0.75-0.77 (Supplementary Figure S5C). Published SC populations broadly expressed neural crest and Schwann cell genes (e.g., *ERBB3*, *L1CAM*, *MAL*, *MBP*, and *PLLP*) (Supplementary Figure S5F), indicating that our SCs are comparable to those from established protocols. *HOX* expression, however, is distinct between our SCs and Majd et al. hPSC-derived SCs, which showed minimal HOX gene expression across all paralog groups. Our DIV64 SCs expressed *HOX1*-*9* paralogs colinearly, whereas primary SCs extended through more caudal groups *HOX10-11* (Figure 6J). This caudal extension is expected since the primary reference pooled tissue-resident SCs across organs from thoracic through lumbosacral regions, and therefore represents a composite of multiple axial levels rather than a single positional identity.^81^ Together, these data demonstrate that TNCs can be efficiently directed into mature SCs that acquire appropriate molecular and morphological features, while broadly retaining their originating *HOX* profile absent from existing hPSC-derived SC models.

Schwann cells are known to promote sensory neuron excitability in rodents^82^, but this interaction has not been tested in a human system. To assess whether our SCs have this functional impact, we cocultured DIV62 SCs with the DIV29 SenNs on MEAs. However, we did not observe a significant increase in spontaneous activity between SenN only cultures and SenN-SC cocultures (Supplementary Figure S4H-J). These results indicate that SC coculture is not sufficient to enhance SenN network activity under these conditions.

## Discussion

We present a high efficiency TNC differentiation protocol that leverages an enriched pool of NMP precursors to generate trunk-specific sensory, sympathetic, and glial lineages through modular differentiation and cryopreservation steps. Other recent TNC methods initially generate ∼50-70% SOX2^+^/TBXT^+^ NMPs prior to neural crest induction; contaminating non-NMP cells contribute to downstream heterogeneity, yielding no more than 50% SOX10^+^ TNCs.^36–39^ By generating >90% SOX2^+^/TBXT^+^ NMPs and adding a resting interval before neural crest induction, we optimized TNC yield to > 95% SOX10^+^ without cell sorting steps. To confirm developmental potential, we differentiated TNCs into SenNs, SympNs, and SCs by adapting published methods^38,46,75,83^. All lineages expressed canonical markers and neurons demonstrated functional activity; notably, although protocols were not optimized for terminal efficiency, we obtained higher SympN yield than previously published^68^ and pure MBP^+^ SCs. We did not assess the myelination capacity of TNC-derived SCs, but future work using neuronal co-cultures would enable evaluation of both electrophysiological support and compact myelin wrapping. Overall, our findings demonstrate the modularity of our differentiation approach: rather than conducting independent protocols to access different trunk PNS lineages, a single TNC source streamlines differentiation and enables cell type-specific optimization. The ability to cryopreserve cells at the NMP and TNC stages, and at key transition points in SC differentiation, further adds quality control checkpoints that reduce batch-to-batch variability and improve reproducibility and distribution of differentiated cell products.

A defining and previously unreported feature of this platform is the retention of truncal regional identity across all three TNC-derived lineages, confirmed by sustained *HOX9* expression. Although other groups have generated hPSC-derived SenNs^17,46,47,84^, SympNs^25,37,41,67–69^, and SCs^75,85,86^, including protocols directed through an NMP-like state, none has reported the *HOX* profiles of resulting neurons and glia. Bulk RNA-seq results revealed that across all three lineages, only our protocols produced hPSC-derived derivatives with colinear expression of trunk-associated HOX genes. Primary DRG and SG expressed discrete *HOX* paralogs compared to continuous expression observed in our DIV36 SenNs and SympNs. This is consistent with recent single-cell and spatial transcriptomics profiling of the human fetal spine, in which the DRG *HOX* code is refined at later developmental stages to retain the truncal source code only, innervated tissue local code only, both, or neither^44^. Primary SCs, by contrast, showed continuous co-linear expression of *HOX* genes resembling hPSC-derived SCs, consistent with fetal Schwann cell precursors carrying the truncal *HOX* code of their neural crest source alongside a local code matching their destination^44^. Together, these findings confirm that *HOX*-defined regional identity is established at the TNC stage and propagates to terminal lineages, raising the possibility of tuning neural crest axial identity to generate derivatives with desired *HOX* profiles.

Neural crest regional identity may contribute to how faithfully these cells model region-specific disease vulnerability and how well they may integrate after transplantation. Neurocristopathies caused by abnormal neural crest development show distinct regional restrictions: cranial neural crest defects underlie Treacher Collins syndrome^87,88^, and vagal and sacral neural crest are linked to Hirschsprung’s disease^89,90^. Using prevalent hPSC-derived cranial and vagal neural crest cells to model trunk-related diseases may therefore fail to capture relevant phenotypes for TNC conditions including neuroblastoma^6,7^, pheochromocytoma and paraganglioma (sympathoadrenal lineages)^91^, hereditary sensory and autonomic neuropathies^11,92^ and familial dysautonomia (DRG/sensory lineages)^8–10^, and Charcot-Marie-Tooth syndrome^6,7^ and peripheral nerve sheath tumors in neurofibromatosis type 1 (Schwann cell lineage). Recent work has also demonstrated that vagal and sacral neural crest have different migratory patterns and differentiation preferences after transplantation into the mouse cecum^37^. Transplantation of *HOX*-matched TNCs and their derivatives remains unexplored. As our understanding of *HOX* gene contributions to neural crest functions evolves, incorporating *HOX* expression profiles into the design of *in vitro* models and cell therapies may more accurately represent *in vivo* biology.

In sum, this work establishes a modular, feeder-free platform for high-efficiency differentiation of TNCs and their downstream lineages from hPSCs. By preserving *HOX*-defined axial identity throughout differentiation, this system provides access to cell types more closely matched to the human trunk PNS than currently available alternatives. The modularity of this platform means additional lineages can be accessed with minimal optimization, and future work will expand this repertoire while improving scalability. We anticipate that this platform will serve as a broadly applicable resource for studying trunk neural crest development, disease modeling, and the production of clinically relevant cell types for regenerative medicine.

## Supplemental Information

Document S1. Figures S1-S5 and Table S1

## Resource Availability

### Lead contact

Further information and requests for resources and reagents should be directed to and will be fulfilled by the lead contact, Nisha Iyer

### Materials availability

No unique reagents were generated in this study.

### Data and code availability

All raw data and code are deposited at https://doi.org/10.7910/DVN/HMPLAO and GEO accession GSE344454. Code used for downstream analysis and visualization is also available at GitHub: https://github.com/IyerSCaRLab/Liao-NeuralCrest-2026.

## Acknowledgement

This study was supported by the Massachusetts Life Sciences Center First Look Award (N.R.I), the Croucher Foundation Scholarship (J.C.) and NIH-NINDS DP2NS140734-01 (N.R.I.).

## Author Contributions

Z. L. – Investigation, Methodology, Visualization, Writing – original draft, Formal analysis

I. R. C. – Investigation, Methodology, Formal analysis

J. C. – Investigation, Formal analysis

L. A. M – Investigation

N. R. I – Conceptualization, Methodology, Writing – original draft, Writing – review & editing, Supervision, Project Administration, Funding Acquisition

## Declaration of generative AI and AI-assisted technologies in manuscript preparation process

During the preparation of this work, the author(s) used Claude (Sonnet 5) to produce code associated with data analyses, data visualization, and sentence-level editing for clarity and concision. After using this tool/service, the author(s) reviewed and edited the content as needed and take(s) full responsibility for the content of the published article.

## Experimental procedures

### Human Pluripotent Stem Cell Maintenance

Three human pluripotent stem cell (hPSC) lines obtained from WiCell were used: WA09 hESCs (H9, female, passages 36-45), WA01 hESCs (H1, male, passages 41-45), and (IMR90)-4 hiPSCs (female, passages 32-36). All cells were maintained in humidified incubators at 37 °C and 5% CO_2_. hPSCs were maintained in Essential 8 media (E8, Gibco) on Matrigel (R&D Systems)-coated six-well tissue culture-treated plates and fed daily. Cells were passaged as colonies at 1:12 with Versene (Gibco) at 70-80% confluency. CEPT cocktail containing 50 nM chroman 1 (Tocris), 5 µM emricasan (Sigma-Aldrich), 1X polyamine (Tocris), and 700 nM trans-ISRIB (Tocris) was used during the first 24 hours after passaging to improve cell survival^93^.

Mycoplasma tests were conducted monthly with the MycoAlert^®^ Mycoplasma Detection Kit (Lonza) following the manufacturer’s instructions.

### NMP Differentiation and Banking

NMPs were differentiated as previously described.^42,43^ Briefly, at 70-80% confluency, hPSCs were singularized with Accutase (Sigma Aldrich), then quenched with spent E8 media. After centrifugation at 300 × g for 5 min at room temperature, hPSCs were resuspended in E8 media containing CEPT and seeded at 1.5 × 10^5^ cells/cm^2^ on Matrigel-coated six-well tissue culture-treated plates. The media was switched to Essential 6 media (E6, Gibco) after 24 hours (DIV0) and E6 media with 200 ng/mL FGF8b (PeproTech) the day after (DIV1). On DIV2 (H0), the cells were incubated in Accutase at 37 °C for two to three minutes, removed from the plate surface in clumps by gently pipetting with a P1000 pipette, then quenched, centrifuged, and split at a 2:3 ratio into NMP media containing E6 media, 200 ng/mL FGF8b, 3 µM CHIR99021 (Tocris), and CEPT. NMP media was changed on DIV4, and clump subculture was repeated on DIV5. NMPs were cryopreserved on DIV7 (H120) as described below.

### TNC Differentiation and Banking

Frozen banks of NMPs were thawed and seeded in E6 media containing CEPT at 1.5×10^5^ cells/cm^2^ on Matrigel-coated 12-well or 24-well tissue culture-treated plates. E6 media was replenished 24 hours later (DIV8) and then switched to TNC media containing E6 media, 3 µM CHIR99021, 10 µM SB431542 (Reprocell), and 1 ng/mL BMP-4 (PeproTech) on DIV9. Cells were maintained in TNC media for six days with daily media changes. On DIV13, the cells were singularized and subcultured at a 2:3 ratio in TNC media containing CEPT. DIV15 TNCs were cryopreserved as described below.

### SenN Differentiation

Frozen TNCs were seeded at 1.0×10^5^ cells/cm^2^ in SenN differentiation media containing CEPT on Matrigel-coated chamber slides for imaging or 24-well tissue culture-treated plates for qRT-PCR. SenN differentiation media consisted of Neurobasal Plus Media (Gibco), 1X N2 supplement (Gibco), 1X B27 Plus supplement (Gibco), 1 µM dbcAMP (Sigma Aldrich), 10 µM DAPT (Tocris), 25 ng/mL BDNF (PeproTech), 25 ng/mL GDNF (PeproTech), 25 ng/mL NT-3 (PeproTech), and 25 ng/mL NGF (PeproTech). Differentiation was carried out for seven days (DIV15-DIV22) before the media was switched to maturation media (differentiation media minus DAPT and cAMP). Half-media changes were performed every other day during the first week of maturation and every three days thereafter. Laminin (Corning) was supplemented at 1μg/mL starting from the second week of maturation onward to improve attachment. Cultures were treated with 10 µM cytosine arabinoside (AraC) from DIV22 to DIV29 to limit proliferation of non-neuronal cells.

### SympN Differentiation

SympN differentiation was adapted from Frith et al.^38^ Briefly, frozen TNCs were seeded at 1.0×10^5^ cells/cm^2^ in sympathoadrenergic progenitor media containing Neurobasal Plus Media, 1X N2 supplement, 1X B27 Plus supplement, 1X GlutaMAX (Gibco), 1X non-essential amino acids (NEAA, Gibco), 50 ng/mL BMP-4, 1 µM smoothened agonist (Sigma Aldrich), and 1 µM purmorphamine (Sigma-Aldrich), with CEPT for the first 24 h. Cells were maintained in this media for four days (DIV15-DIV19) before the media was switched to SympN differentiation media containing Neurobasal Plus Media, 1X N2 supplement, 1X B27 Plus supplement, 1X GlutaMAX, 1X NEAA, 200 μM ascorbic acid (Sigma Aldrich), 10 ng/mL BDNF, 10 ng/mL GDNF, and 10 ng/mL NGF. 1 µg/mL of laminin was supplemented from DIV29 to improve attachment. Cultures were treated with 10 µM AraC from DIV22 to DIV29 to limit proliferation of non-neuronal cells.

### SC Differentiation

SC differentiation was adapted from Majd et al.^75^ Frozen TNCs were thawed then seeded at approximately 1.0×10^7^ cells per non-tissue culture treated 100 mm dish (Fisher Scientific, 3471) in media containing Neurobasal media (Gibco), 10 ng/mL FGF2 (PeproTech), 3 µM CHIR99021, 1X N2 supplement, 1X B27 supplement , 1X GlutaMAX , and 1X MEM NEAA. Petri dishes were kept on an orbital shaker to ensure spheroid suspension. Spheroid culture was maintained until DIV33 to support glial progenitor expansion, with media refreshed every two days and spheroids passaged with Accutase every four days to maintain the density at 1.0×10^7^ cells per plate. On DIV33, aggregates were dissociated and seeded at 1.0×10^5^ cells/cm² onto plates coated with poly-L-ornithine (15 µg/mL, Sigma Aldrich), laminin (2 µg/mL, Corning), and fibronectin (2 µg/mL, R&D Systems) in Schwann cell media (ScienCell) without fetal bovine serum or penicillin–streptomycin. From DIV35 to DIV42, Schwann cell progenitors were fed daily with Schwann cell media supplemented with 10 µM SB431542 and 100 µM dbcAMP. dbcAMP was withdrawn on DIV42 and SB431542 on DIV45, after which SCs were fed with Schwann cell media alone. Half media changes were performed every other day and cells were passaged with Accutase when cultures were 100% confluent. SCs were cryopreserved at DIV33, DIV45, and DIV62 following methods described below.

### Cryopreservation

To cryopreserve progenitors (NMPs, TNCs, Schwann cell precursors), cultures were singularized in Accutase at 37 °C on an orbital shaker, then quenched with the spent media in which they had been cultured. After centrifugation at 300 × g for five minutes at room temperature, the supernatant was aspirated, and cells were gently resuspended in base media with 10% dimethyl sulfoxide (Sigma Aldrich) and CEPT. The cryovials containing 1 mL of single-cell suspension were first frozen with a CoolCell Freezing System (Gibco) at -80 °C, then transferred to a liquid nitrogen tank for long-term storage.

### Immunocytochemistry

Cells were washed twice with DPBS (Gibco) before they were fixed with 4% paraformaldehyde (Thermo Scientific Chemicals) for 10 minutes, washed twice more, and blocked plus permeabilized in 1X TRIS-buffered saline (TBS, Thermo Scientific Chemicals) containing 5% normal donkey serum (Sigma Aldrich) and 0.3% Triton X-100 (Fisher Scientific) for one hour at room temperature. Samples were incubated in primary antibodies (Supplementary Table S1) overnight at 4°C, washed three times for ten minutes on an orbital shaker in TBS containing 0.3% Triton X-100, then incubated in Alexa Fluor secondary antibodies (1:500) at room temperature for one hour. The secondary antibodies were washed three times for 15 minutes each on a shaker. The cells were stained with DAPI (1:2000) for ten minutes and washed once more with TBS before being mounted with Prolong Gold Antifade Mountant (Invitrogen). For sensitive terminal cell types including neurons and Schwann cells on glass-bottom plates, they were fixed with 2% paraformaldehyde in media for 20 minutes, and half-volume washes were performed to avoid lifting cells from the culture surface. Images were taken on the Molecular Devices ImageXpress Micro Confocal High-Content Imaging System or Thermo Fisher Scientific EVOS M5000. Differentiation efficiencies were quantified from manual counts. Cell counts per replicate are reported in the corresponding figure legends. For primary and secondary antibodies used in this study, please see Key Resources Table.

### Quantitative Real-Time Polymerase Chain Reaction

Total RNA was extracted using the TRIzol™ Reagent and Phasemaker™ Tubes Complete System (Invitrogen) following the manufacturer’s instructions. cDNA was synthesized with the SuperScript™ IV First-Strand Synthesis System (Invitrogen) according to the manufacturer’s instructions using the MiniAmp™ Thermal Cycler (Applied Biosystems). TaqMan Gene Expression Assays (Thermo Fisher) and TaqMan Gene Expression Master Mix (Applied Biosystems) were run on the QuantStudio3 Real-Time PCR System. *RPS18* served as the housekeeping gene, and relative gene expression was calculated using the comparative ΔΔC_t_ method. TaqMan assays are listed in the Key Resources Table.

### Flow Cytometry

Frozen banks of NMPs and TNCs were thawed immediately before staining. Intracellular markers were stained using the BD Pharmingen™ Transcription Factor Buffer Set (BD Biosciences) according to the manufacturer’s instructions. Samples stained with secondary antibody alone served as negative controls. Gating and analyses were performed on Floreada.io.

### Microelectrode Arrays

Recordings were performed on the Maestro Edge MEA System (Axion Biosystems) using 24-well MEA plates. TNC banks were thawed, and a 10 µL droplet of 1 × 10^5^ cells was seeded onto Matrigel-coated recording area either in SenN differentiation media or sympathoadrenergic progenitor media with CEPT. Five-minute baseline recordings were acquired every three days at 37 °C and 5% CO_2_. For drug treatments, five minutes of activity was recorded beginning 60s after the addition of 500 nM of capsaicin (Tocris) to SenN cultures, and two minutes of activity was recorded beginning 30s after the addition of 4 µM of nicotine (Sigma Aldrich) to SympN cultures. Bursts were defined as at least five spikes within a 100 ms interval. Because vehicle and drug treatments were performed in separate wells, activity was normalized to each well’s baseline before drug treatment. For SenN and SC cocultures, SenNs were differentiated on MEAs as described above. At DIV29, frozen DIV62 SCs were thawed and seeded at 1 × 10^5^ cells per well. After coculturing for 25 days, spontaneous activity was recorded.

### Calcium Imaging

On DIV31-33 cultures of SenNs were incubated in Fluo-4 AM (Invitrogen) with 0.1% Pluronic F-127 for one hour at room temperature, then washed three times with DPBS before switching back to SenN maturation media for imaging. Imaging was performed on an ImageXpress Micro Confocal High-Content Imaging System at 37 °C and 5% CO_2_ with a 20X objective. After 30 minutes of acclimation in maturation media in the imaging chamber, baseline activity was recorded at 5 frames per second for three minutes. Afterwards, cells were treated either with 500 nM capsaicin or vehicle (DMSO) for 30 minutes and recorded using the same parameters. Regions of interest (ROIs) were outlined manually on FIJI and mean grey values extracted across all timepoints. A background mean grey value was subtracted from each replicate, and background-adjusted values were used for all downstream analyses. The ΔF/F_base_ values were calculated using [F(t)-F(0)]/F(0), with F(0) being the average of the lowest 10% mean grey values in the session. ROIs were classified as active and retained for analysis if their ΔF/F_base_ value exceeded 0.2 either before or after treatment. Mean ΔF/F_base_ from selected ROIs were compared between vehicle- and capsaicin-treated cultures.

### Bulk RNA sequencing and Bioinformatics Analysis

Total RNA for bulk RNA sequencing was isolated as described in the qRT-PCR method for samples generated in this study. RNA poly-A enrichment, library prep, and sequencing on NovoSeq X Plus Series with 150 bp paired-end reads were performed by Novogene. The nf-core/rnaseq pipeline was used to pre-process reads using FASTQC, align reads to the hg38 human reference genome with GENCODE v49 annotations using STAR, quantify reads with SALMON, and produce a gene expression matrix. Samples from other publications were obtained from the NCBI Sequence Read Archive (SRA) and processed with the same nf-core/rnaseq pipeline to ensure consistency across datasets.

Differential gene expression analysis was performed on RStudio Server using DESeq2. Raw gene counts were normalized using the DESeq2 variance stabilizing transformation (VST) for quality control and visualization. Principal Component Analysis (PCA) was performed for using VST-transformed expression values after filtering for lowly-expressed genes to assess sample clustering based on dataset source. Heatmap visualization of *HOX* genes and selected marker genes was performed using the pheatmap R package. The correlation matrix was computed in R using Spearman’s rank correlation coefficient, calculated from VST-transformed expression values across all pairwise sample comparisons. The plots were generated using the pheatmap R package.

### Quantification and Statistical Analysis

Statistical details for each experiment, including the test used, the definition and value of n, dispersion measures, and exact p values, are reported in the corresponding figure legends. Data are presented as mean ± standard deviation, and *n* refers to independent biological replicates. A biological replicate was defined as one independent differentiation started from a different passage of hPSCs. Statistical significance was defined as p < 0.05.

Analyses were performed in GraphPad Prism. Comparisons of two groups were made by unpaired Welch’s t test or by Kolmogorov–Smirnov test where the assumption of normality was not met, as assessed by the Shapiro-Wilk test. Comparisons of three or more groups were made by one-way ANOVA with Tukey’s or Dunnett’s post hoc test, or by Kruskal–Wallis test with Dunn’s post hoc test for non-parametric data.

## Key resources table

| REAGENT or RESOURCE | SOURCE | IDENTIFIER |
|---|---|---|
| Antibodies |  |  |
| Mouse monoclonal CDX2 | Novus Biologicals | NB253247; RRID: AB_3332436 |
| Rabbit monoclonal SOX2 | Cell Signaling Technology | 3579 |
| Goat polyclonal TBXT | R&D Systems | AF2085; RRID: AB_2200235 |
| Mouse monoclonal AP2α | Santa Cruz | sc-12726; RRID: AB_667767 |
| Chicken polyclonal SOX2 | Novus Biologicals | NBP3-31961; RRID: AB_3753024 |
| Rabbit polyclonal PAX6 | BioLegend | 901301; RRID: AB_2565003 |
| Goat polyclonal SOX10 | R&D Systems | AF2864; RRID: AB_442208 |
| Chicken polyclonal TUJ1 | Novus Biologicals | NB100-1612; RRID: AB_10000548 |
| Mouse monoclonal BRN3A | Santa Cruz | sc-8429; RRID: AB_626765 |
| Rabbit polyclonal PRPH | Millipore Sigma | AB1530; RRID: AB_90725 |
| Goat polyclonal ISL1 | R&D Systems | AF1837; RRID: AB_2126324 |
| Mouse monoclonal SCN10A | Bio-Techne | NBP1-47615; RRID: AB_10010572 |
| Rabbit polyclonal TRPV1 | Novus Biologicals | NBP1-97417; RRID: AB_11137892 |
| Goat polyclonal CGRP | Abcam | ab36001; RRID: AB_725807 |
| Rabbit polyclonal SCN9A | Abcam | ab65167; RRID: AB_2301407 |
| Mouse monoclonal TH | ImmunoStar | 22941; RRID: AB_572268 |
| Rabbit monoclonal PHOX2B | Abcam | ab183741; RRID: AB_2857845 |
| Goat polyclonal ChAT | Millipore | AB144P; RRID: AB_2079751 |
| Goat MBP | Novus Biologicals | NB410107 |
| Rabbit monoclonal PMP22 | Novus Biologicals | NBP2-67068 |
| Rabbit superclonal S100β | Thermo Fisher | 710363; RRID: AB_2532695 |
| Donkey anti-Goat IgG (H+L) Cross-Adsorbed Secondary Antibody, Alexa Fluor™ 488 | Thermo Fisher | A11055; RRID: AB_2534102 |
| Donkey anti-Mouse IgG (H+L) Highly Cross-Adsorbed Secondary Antibody, Alexa Fluor™ 647 | Thermo Fisher | A31571; RRID: AB_162542 |
| Donkey anti-Rabbit IgG (H+L) Highly Cross-Adsorbed Secondary Antibody, Alexa Fluor™ 555 | Thermo Fisher | A31572; RRID: AB_162543 |
| Donkey anti-Chicken IgG (H+L) Highly Cross-Adsorbed Secondary Antibody, Alexa Fluor™ 594 | Thermo Fisher | A78951 |
| Bacterial and virus strains |  |  |
| Biological samples |  |  |
| Chemicals, peptides, and recombinant proteins |  |  |
| Matrigel/Cultrex | R&D Systems | 3433-010-01 |
| Chroman 1 | Tocris | 7163 |
| Emricasan | Sigma-Aldrich | SML2227 |
| Polyamine | Tocris | 7739 |
| Trans-ISRIB | Tocris | 5284 |
| Versene | Gibco | 15040066 |
| Accutase | Sigma Aldrich | A6964 |
| DMEM/F12, HEPES | Gibco | 11330057 |
| Essential 8 Media | Gibco | A1517001 |
| Essential 6 Media | Gibco | A1516401 |
| DPBS, -Ca<sup>2+</sup>/-Mg<sup>2+</sup> | Fisher Scientific (Gibco) | 14-190-250 |
| UltraPure™ DNase/RNase-Free Distilled Water | Invitrogen | 10977015 |
| Paraformaldehyde Solution, 4% in PBS | Thermo Scientific Chemicals | J19943.K2 |
| TBS | Thermo Scientific Chemicals | J60764K7 |
| Normal donkey serum | Sigma Aldrich | S30-M |
| Triton X-100 | Fisher Scientific | BP151-100 |
| Prolong Gold Antifade Mountant | Invitrogen | P36930 |
| CHIR99021 | Tocris | 4423 |
| FGF-8b | Peprotech | 100-25-01M |
| SB431542 | Reprocell | 04-0010-10 |
| BMP-4 | Peprotech | 120-05-100UG |
| Smoothened agonist | Sigma Aldrich | 566661 |
| Purmorphamine | Sigma Aldrich | 540223-5MG |
| 30% BSA Solution | Sigma Aldrich | 126626-50ML |
| BDNF | Peprotech | 450-02-100UG |
| GDNF | Peprotech | 450-10-100UG |
| NT-3 | Peprotech | 450-03-100UG |
| NGF | Peprotech | 450-01-100UG |
| DAPT | Tocris | 2634 |
| dbcAMP | Sigma Aldrich | D0260-5MG |
| Laminin | Corning | 354232 |
| DMSO | Sigma Aldrich | D2650-100ML |
| Neurobasal Plus Medium | Gibco | A3582901 |
| Neurobasal Medium | Gibco | 21103049 |
| B27 Plus Supplement | Gibco | A3582801 |
| B27 Supplement | Gibco | 17504044 |
| N2 Supplement | Gibco | 17502048 |
| MEM Non-Essential Amino Acids Solution | Gibco | 11140050 |
| GlutaMAX | Gibco | 5050061 |
| L-ascorbic acid | Sigma Aldrich | A8960 |
| Anti-Anti | Gibco | 15240062 |
| FGF-2 | Peprotech | 10018B |
| Schwann Cell Medium | ScienCell | 1701 |
| Poly-L-ornithine hydrobromide | Millipore Sigma | P3655-50MG |
| Fibronectin | R&D Systems | 43-000-1002 |
| Capsaicin | Tocris | 0462 |
| Nicotine | Sigma Aldrich | SML1236 |
| Fluo-4 AM | Invitrogen | F14201 |
| Pluronic F-127 | Sigma Aldrich | P2443-250G |
| 1-β-D-Arabinofuranosylcytosine | Millipore Sigma | 251010-1GM |
| Critical commercial assays |  |  |
| MycoAlert® Mycoplasma Detection Kit | Lonza | LT07 |
| BD Pharmingen™ Transcription Factor Buffer Set | BD Biosciences | 562574 |
| TRIzol™ Reagent and Phasemaker™ Tubes Complete System | Invitrogen | A33251 |
| SuperScript™ IV First-Strand Synthesis System | Invitrogen | 18091200 |
| TaqMan Gene Expression Master Mix | Applied Biosystems | 4369016 |
| RPS18 TaqMan Gene Expression Assay | Thermo Fisher | Hs01375212_g1 |
| HOXA5 TaqMan Gene Expression Assay | Thermo Fisher | Hs00430330_m1 |
| HOXC6 TaqMan Gene Expression Assay | Thermo Fisher | Hs00171690_m1 |
| HOXC9 TaqMan Gene Expression Assay | Thermo Fisher | Hs00396786_m1 |
| HOXD10 TaqMan Gene Expression Assay | Thermo Fisher | Hs00157974_m1 |
| SOX10 TaqMan Gene Expression Assay | Thermo Fisher | Hs00366918_m1 |
| TFAP2A TaqMan Gene Expression Assay | Thermo Fisher | Hs01029413_m1 |
| POU4F1 TaqMan Gene Expression Assay | Thermo Fisher | Hs00366711_m1 |
| TRPV1 TaqMan Gene Expression Assay | Thermo Fisher | Hs00218912_m1 |
| SCN10A TaqMan Gene Expression Assay | Thermo Fisher | Hs01045137_m1 |
| SCN11A TaqMan Gene Expression Assay | Thermo Fisher | Hs00204222_m1 |
| TRPA1 TaqMan Gene Expression Assay | Thermo Fisher | Hs00175798_m1 |
| PHOX2B TaqMan Gene Expression Assay | Thermo Fisher | Hs00243679_m1 |
| DβH TaqMan Gene Expression Assay | Thermo Fisher | Hs01089840_m1 |
| PMP22 TaqMan Gene Expression Assay | Thermo Fisher | Hs00165556_m1 |
| MBP TaqMan Gene Expression Assay | Thermo Fisher | Hs00921945_m1 |
| Deposited data |  |  |
| Bulk-RNAseq | This Paper |  |
| Raw and analyzed data | This Paper; Harvard Dataverse | https://doi.org/10.7910/DVN/HMPLAO |
| Code for RNAseq analysis | This Paper; GitHub | https://github.com/IyerSCaRLab/Liao-NeuralCrest-2026 |
| Experimental models: Cell lines |  |  |
| WA09 | WiCell | NIHhESC-10-0062 |
| WA01 | WiCell | NIHhESC-10-0043 |
| iPS(IMR90)-4 | WiCell | WISCi004-B |
| Experimental models: Organisms/strains |  |  |
| Oligonucleotides |  |  |
| Recombinant DNA |  |  |
| Software and algorithms |  |  |
| FIJI (v2.16.0/1.54p) | FIJI | https://fiji.sc |
| GraphPad PRISM (v10.4.2 (534)) | GraphPad Software | RRID: SCR_002798 |
| Floreada | https://floreada.io/ | https://floreada.io/ |
| MetaXpress (v6.7.2.290) | Mn |  |
| Nextflow (v26.04.3) | Di Tommaso et al.<sup>94</sup> | https://www.nextflow.io/ |
| nf-core/rnaseq(v3.26.0) | Ewels et al.<sup>95</sup> | https://nf-co.re/rnaseq |
| FastQC (v0.12.1) | Babraham Bioinformatics | https://www.bioinformatics.babraham.ac.uk/projects/fastqc/ |
| STAR (v2.7.11b) | Dobin et al.<sup>96</sup> | https://github.com/alexdobin/STAR |
| Salmon (v1.10.3) | Patro et al.<sup>97</sup> | https://combine-lab.github.io/salmon/ |
| Samtools (v1.23.1) | Li et al.<sup>98</sup> | https://www.htslib.org/ |
| R (v4.6.0) | R Core Team | https://www.R-project.org/ |
| DESeq2 (v1.52.0) | Love et al.<sup>99</sup> | https://bioconductor.org/packages/devel/bioc/vignettes/DESeq2/inst/doc/DESeq2.html#acknowledgments |
| ggplot2 (v4.0.3) | H. Wickham<sup>100</sup> | https://ggplot2.tidyverse.org |
| pheatmap (v1.0.13) | Raivo Kolde | https://www.rdocumentation.org/packages/pheatmap/versions/1.0.13/topics/pheatmap |
| Other |  |  |
| ImageXpress Micro Confocal | Molecular Devices | N/A |
| EVOS<sup>TM</sup> M5000 | Invitrogen | AMF5000 |
| Spectrophotometer/Fluorometer | DeNovix | DS-11 FX |
| MC-24R Refrigerated Microcentrifuge | Benchmark Scientific Inc. | C 2417-R |
| MiniAmp Thermal Cycler | Applied Biosystems | A37028 |
| QuantStudio<sup>TM</sup> 3 Real-Time PCR Instrument | Applied Biosystems | A28132 |
| Maestro Edge MEA System | Axion Biosystems | Maestro Edge |
| ID7000 Spectral Cell Analyzer | Sony | LE-ID7000A |
| Aurora Spectral Flow Cytometer | CytekBio | N/A |

## Supplemental Information

Supplementary Figures S1-S5 and Table S1

**Supplementary Figure S1.**
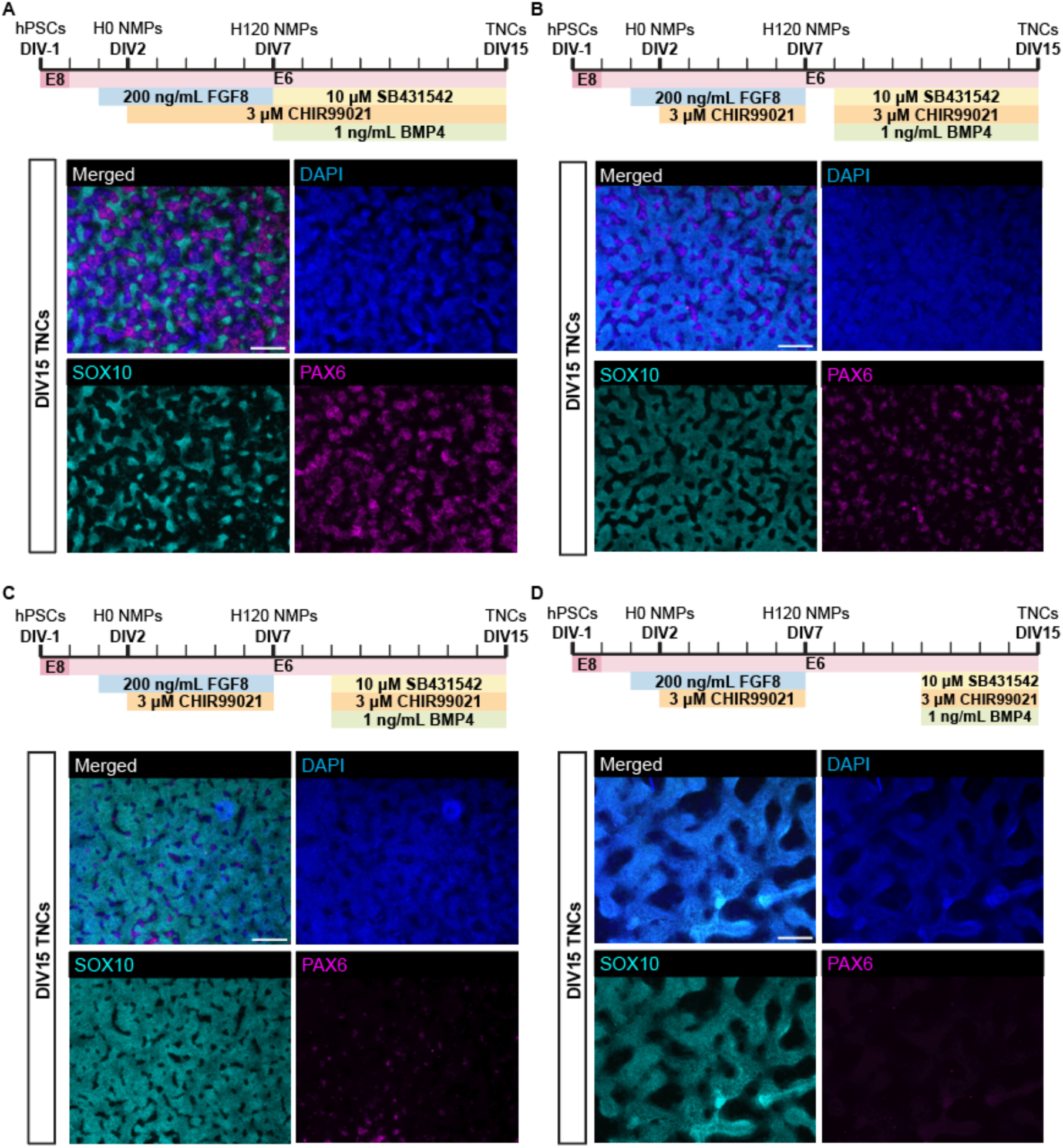
A two-day delayed exposure to neural crest induction after NMP plating optimizes TNC yield. (A) Schematic of direct exposure to neural crest induction morphogens post replating from NMPs. Immunocytochemistry staining for neural crest marker SOX10 (cyan) and spinal progenitor marker PAX6 (magenta) at DIV15. Scale bar = 500µm. (B) Schematic of one-day delayed exposure to neural crest induction morphogens post replating from NMPs. Immunocytochemistry staining shows neural crest marker SOX10 (cyan) and spinal progenitor marker PAX6 (magenta) at DIV15. Scale bar = 500µm. (C) Schematic of two-day delayed exposure to neural crest induction morphogens post replating from NMPs. Immunocytochemistry staining shows neural crest marker SOX10 (cyan) and spinal progenitor marker PAX6 (magenta) at DIV15. Scale bar = 500µm. (D) Schematic of four-day delayed exposure to neural crest induction morphogens post replating from NMPs. Immunocytochemistry staining shows neural crest marker SOX10 (cyan) and spinal progenitor marker PAX6 (magenta) at DIV15. Scale bar = 500µm.

**Supplementary Figure S2.**
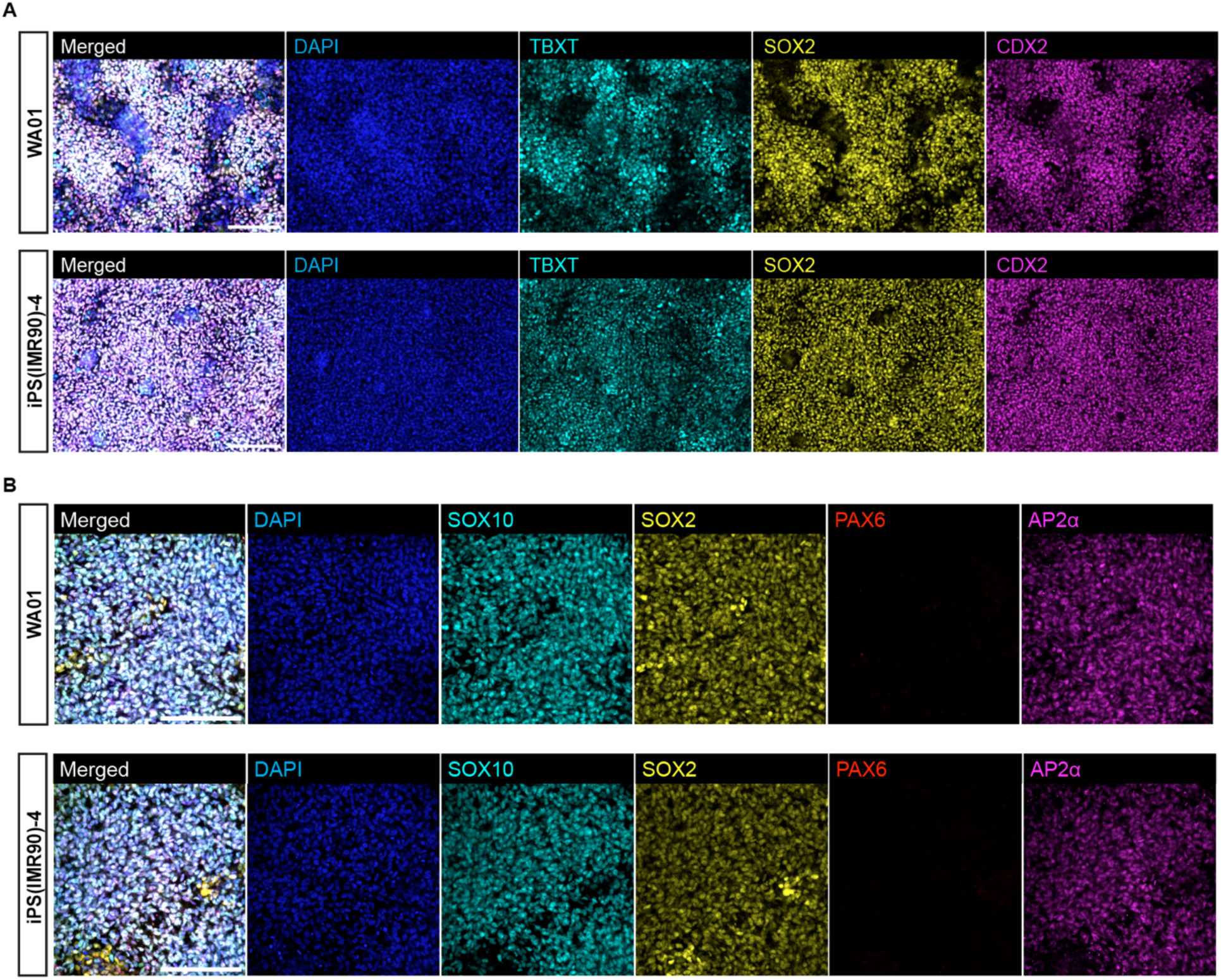
Differentiation of NMPs and TNCs from WA01 and iPS(IMR90)-4 lines. (A) Immunocytochemistry staining of H120 NMPs at DIV7. Co-expression of BRACHYURY (T, cyan), SOX2 (yellow), and CDX2 (magenta) demonstrates bipotency for ectodermal and mesodermal fate and positivity for upstream *HOX* gene regulator. Top panel, WA01 hESCs, bottom panel, iPS(IMR90)-4 iPSCs. Scale bar = 150 µm. (B) Immunocytochemistry staining for neural crest markers SOX10 (cyan) and AP2*α* (magenta), as well as neuroectoderm marker SOX2 (yellow) at DIV15. Top panel, WA01 hESCs, bottom panel, iPS(IMR90)-4 iPSCs. Scale bar = 150 µm.

**Supplementary Figure S3.**
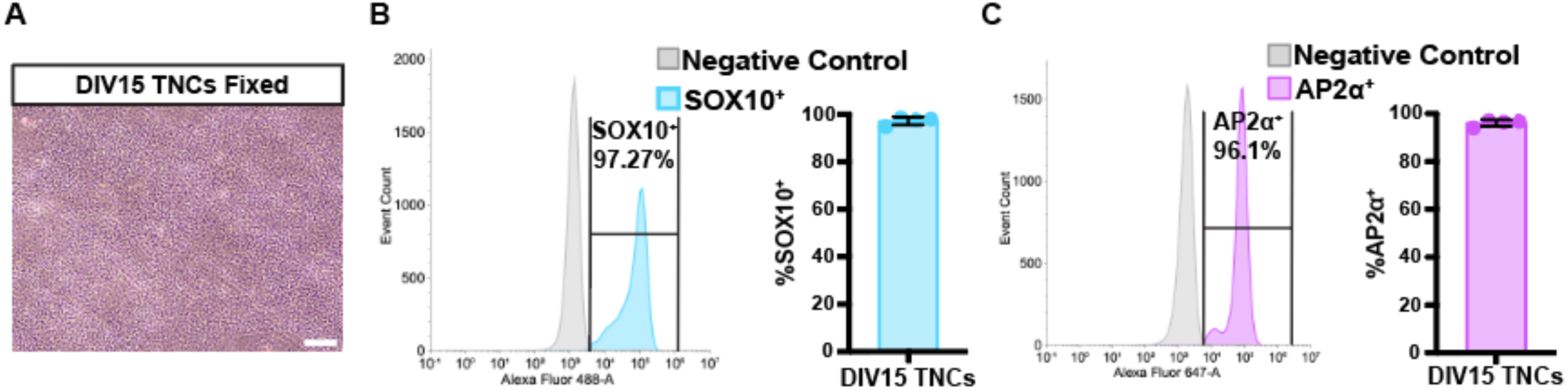
Quantification of individual neural crest markers. (A) Brightfield image of DIV15 TNCs in monolayer post-fixation. Scale bar = 1mm. (B) Flow cytometry quantification for percentage of SOX10^+^ cells at DIV15. SOX10^+^ 95.15% ± 3.49%; n = 6 biological replicates with 3 different hPSC cell lines. (C) Flow cytometry quantification for percentage of AP2*α*^+^ cells at DIV15. AP2*α*^+^ 97.10% ± 1.73%; n = 6 biological replicates with 3 different hPSC cell lines.

**Supplementary Figure S4.**
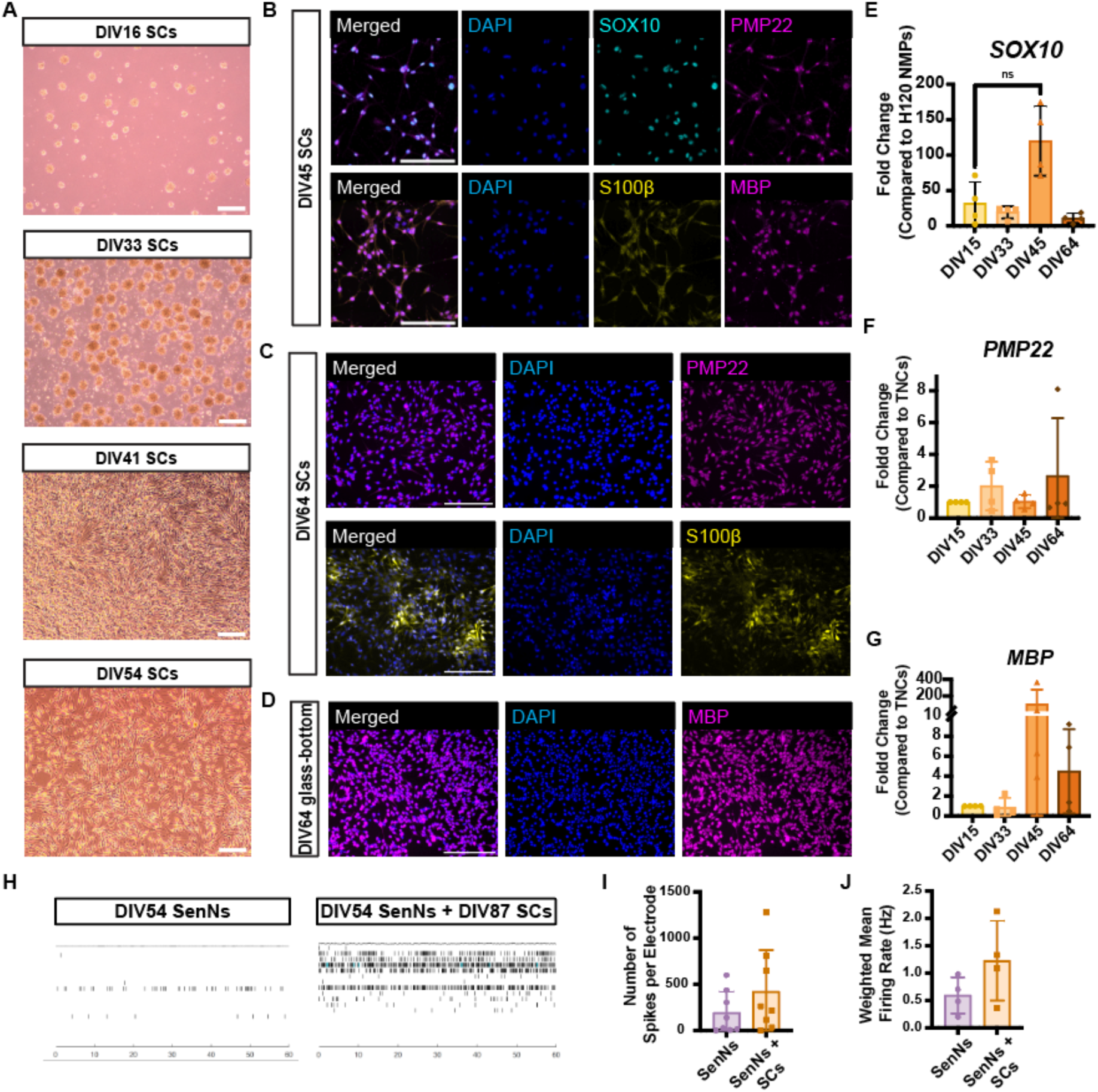
Additional characterizations of immature and mature SCs. (A) Brightfield images of SCs at DIV16, DIV33, DIV41, and DIV54. Scale bar = 500 µm. (B) Representative immunocytochemistry staining of DIV45 SC progenitors showing SOX10 (cyan, upper panel), PMP22 (magenta, upper panel), S100β (yellow, lower panel), and MBP (magenta, lower panel). Scale bar = 200 µm. (C) Representative immunocytochemistry staining of DIV64 SCs on plastic-bottom plates showing PMP22 (magenta, upper panel) and S100 (yellow, lower panel). Scale bar = 200 µm. (D) Representative immunocytochemistry staining of DIV64 SCs on glass-bottom plates showing nuclear MBP expression (magenta). Scale bar = 200 µm. (E) qRT-PCR for neural crest marker SOX10 at DIV33, DIV45, and DIV64. Error bars represent mean ± SD. n = 4 biological replicates. Kruskal-Wallis test with Dunn’s post hoc test, p = 0.0137. (F) qRT-PCR for PMP22 at DIV33, DIV45, and DIV64. Error bars represent mean ± SD. n = 4 biological replicates. Kruskal-Wallis test, p = 0.8344. (G) qRT-PCR for MBP at DIV33, DIV45, and DIV64. Error bars represent mean ± SD. n = 4 biological replicates. Kruskal-Wallis test with Dunn’s post hoc test, p = 0.0165. (H) Spontaneous activity raster plots of DIV54 SenNs alone or cocultured with DIV87 SCs. (I) Number of spikes per electrode of DIV54 SenNs alone or cocultured with DIV87 SCs. Error bars represent mean ± SD. n = 8 wells on the MEA. Welch’s t test, p = 0.2288. (J) Weighted mean firing rate of DIV54 SenNs alone or cocultured with DIV87 SCs. Error bars represent mean ± SD. n = 4 wells on the MEA. Welch’s t test, p = 0.1639.

**Supplementary Figure S5.**
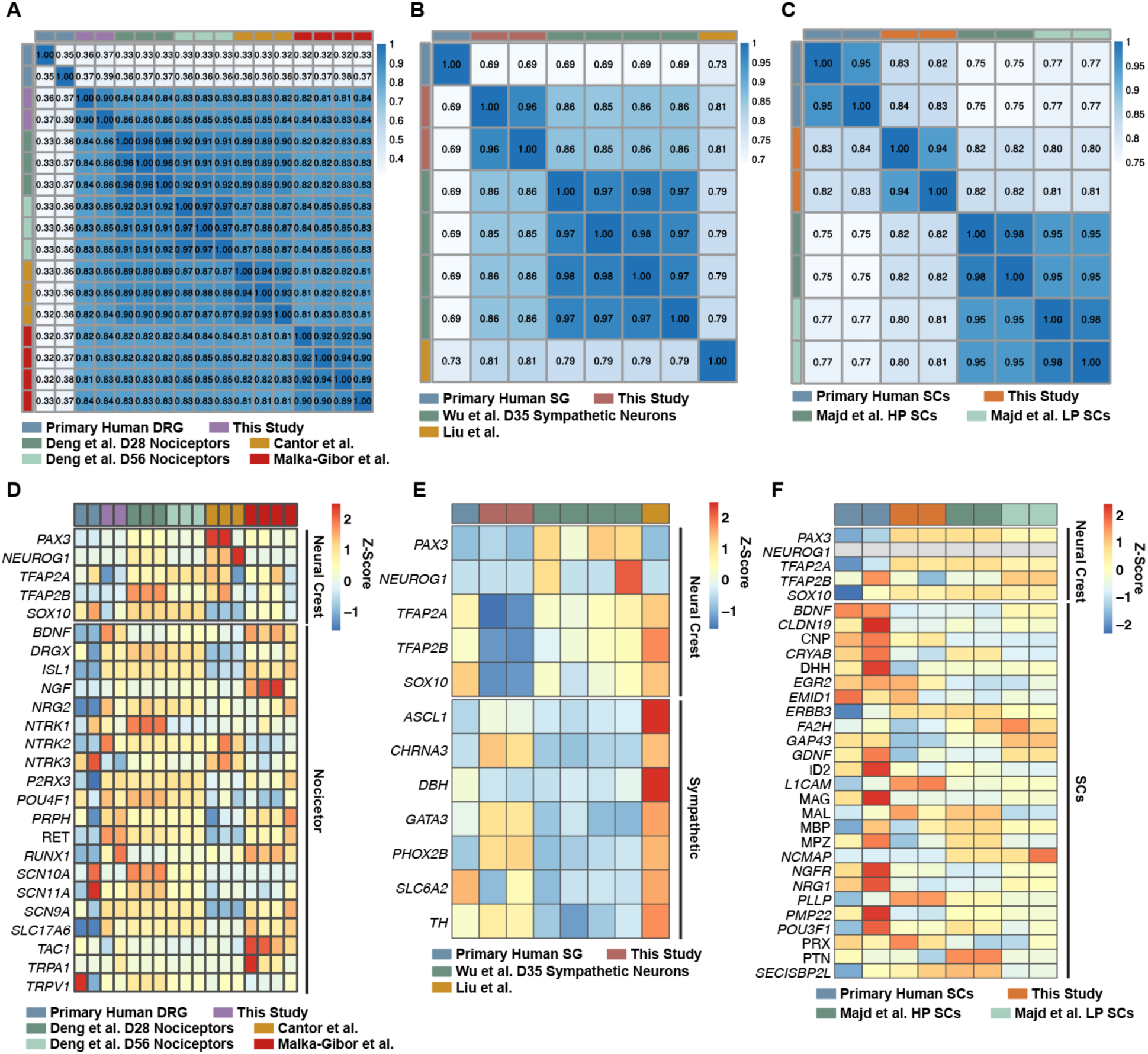
Bulk RNA-seq of cell marker genes for SenNs, SympNs, and SCs. (A) Spearman correlation matrix comparing DIV36 SenNs to other hPSC-derived SenNs and primary DRG. (B) Spearman correlation matrix comparing DIV36 SympNs to other hPSC-derived SympNs and primary SG. (C) Spearman correlation matrix comparing DIV64 SCs to other hPSC-derived SCs and primary SCs. (D) Heatmap showing neural crest and nociceptor genes in primary human DRG, DIV36 SenNs, Deng et al. (2023) nociceptors, Cantor et al. (2022) sensory neurons, and Malka-Gibor et al. (2026) sensory neurons. (E) Heatmap showing neural crest and sympathetic genes in primary human SG, DIV36 SympNs, Wu et al. (2024) SympNs, and Liu et al. (2026) sympathetic organoids. (F) Heatmap showing neural crest and SCs genes in primary human SCs, DIV64 SCs, and Majd et al. (2023) SCs.

**Supplementary Table S1.** Primary Antibody Dilutions.

| **Antibody** | **Vendor** | **Identifier** | **Dilution** |
|---|---|---|---|
| Mouse monoclonal CDX2 | Novus Biologicals | NB253247; RRID: AB_3332436 | 1:500 |
| Rabbit monoclonal SOX2 | Cell Signaling Technology | 3579 | 1:400 |
| Goat polyclonal TBXT | R&D Systems | AF2085; RRID: AB_2200235 | 1:200 |
| Mouse monoclonal AP2α | Santa Cruz | sc-12726; RRID: AB_667767 | 1:50 |
| Chicken polyclonal SOX2 | Novus Biologicals | NBP3-31961; RRID: AB_3753024 | 1:200 |
| Rabbit polyclonal PAX6 | BioLegend | 901301; RRID: AB_2565003 | 1:200 |
| Goat polyclonal SOX10 | R&D Systems | AF2864; RRID: AB_442208 | 1:200 |
| Chicken polyclonal TUJ1 | Novus Biologicals | NB100-1612; RRID: AB_10000548 | 1:500 |
| Mouse monoclonal BRN3A | Santa Cruz | sc-8429; RRID: AB_626765 | 1:50 |
| Rabbit polyclonal PRPH | Millipore Sigma | AB1530; RRID: AB_90725 | 1:1000 |
| Goat polyclonal ISL1 | R&D Systems | AF1837; RRID: AB_2126324 | 1:500 |
| Mouse SCN10A | Bio-Techne | NBP1-47615 | 1:200 |
| Rabbit TRPV1 | Novus Biologicals | NBP1-97417 | 1:500 |
| Goat polyclonal CGRP | Abcam | ab36001; RRID: AB_725807 | 1:200 |
| Rabbit polyclonal SCN9A | Abcam | ab65167; RRID: AB_2301407 | 1:200 |
| Mouse monoclonal TH | ImmunoStar | 22941; RRID: AB_572268 | 1:1000 |
| Rabbit monoclonal PHOX2B | Abcam | ab183741; RRID: AB_2857845 | 1:1000 |
| Goat polyclonal ChAT | Millipore | AB144P; RRID: AB_2079751 | 1:200 |
| Goat MBP | Novus Biologicals | NB410107 | 1:2000 |
| Rabbit monoclonal PMP22 | Novus Biologicals | NBP2-67068 | 1:100 |
| Rabbit superclonal S100β | Thermo Fisher | 710363; RRID: AB_2532695 | 1:200 |
| Donkey anti-Goat IgG (H+L) Cross-Adsorbed Secondary Antibody, Alexa Fluor™ 488 | Thermo Fisher | A11055; RRID: AB_2534102 | 1:500 |
| Donkey anti-Mouse IgG (H+L) Highly Cross-Adsorbed Secondary Antibody, Alexa Fluor™ 647 | Thermo Fisher | A31571; RRID: AB_162542 | 1:500 |
| Donkey anti-Rabbit IgG (H+L) Highly Cross-Adsorbed Secondary Antibody, Alexa Fluor™ 555 | Thermo Fisher | A31572; RRID: AB_162543 | 1:500 |
| Donkey anti-Chicken IgG (H+L) Highly Cross-Adsorbed Secondary Antibody, Alexa Fluor™ 594 | Thermo Fisher | A78951 | 1:500 |

